# Macrophage-fibroblast oncofetal hubs shape an immunosuppressive microenvironment in high-risk neuroblastoma

**DOI:** 10.64898/2026.12.16.774533

**Authors:** Javiera Villar, Carlos de la Calle Fabregat, Farida Elshaer, Margaux Gardet, Marco Moreira, Ziyi Li, Lucie Madrange, Leticia Gonçalves, Lucie Maisonneuve, Clémence Cornuot, Benoit Kloeckner, Fanny Martin, Kevin Mulder, Aurore Pire, Florent Guerin, Charlotte Mussini, Dominique Berrebi, Aymeric Silvin, Pierre Khneisser, Jerry Kok Yen Chan, Dominique Valteau, Pablo Berlanga, Véronique Minard-Colin, Claudia Pasqualini, Florent Ginhoux

## Abstract

Neuroblastoma is an embryonal pediatric malignancy characterized by marked clinical heterogeneity and an immunologically cold tumor microenvironment. Although macrophages and cancer-associated fibroblasts (CAFs) have been implicated in disease progression, the cellular and molecular interactions underlying their organization remain poorly understood. Here, we integrate single-cell RNA sequencing, spatial transcriptomics, multiplex immunofluorescence and functional assays to characterize the stromal and myeloid landscape of neuroblastoma in relation to fetal adrenal development. We uncover a previously unrecognized spatial segregation of macrophage subsets within the adrenal tumor microenvironment and identify a stromal niche formed by C1q-expressing monocyte-derived macrophages and POSTN^+^ CAFs displaying oncofetal features, that is markedly expanded in high-risk patients. Cell communication analyses identify CSF-1 and TIMP1 as candidate mediators of fibroblast to macrophage signaling, supported by their expression and spatial organization in tumor tissues. We further identify tumor-derived developmental ligands potentially involved in stromal reprogramming and demonstrate that neuroblastoma secretome induces POSTN^+^ CAF-associated transcriptional program. Finally, increased estimated POSTN^+^ CAF abundance is independently associated with poor event-free survival in an independent neuroblastoma cohort. Together, our findings suggest that neuroblastoma co-opts developmental programs to establish macrophage-fibroblast niches associated with aggressive disease.

## Introduction

Neuroblastoma (NBL) is a pediatric cancer of embryonic origin that arises from neural crest-derived precursors of the sympathetic nervous system^1,2^ and accounts for 15% of pediatric cancer-related deaths^3^. NBL tumors can emerge anywhere along the sympathetic chain, including the paraspinal, celiac, and superior cervical ganglia, although the majority originate in the adrenal medulla. NBL exhibits striking clinical heterogeneity, ranging from spontaneously regressing tumors to highly aggressive metastatic disease. Current therapeutic strategies, which integrate multimodal therapy with risk-adapted intensity, rely on the consensus International Neuroblastoma Risk Group (INRG) classification system^4^. Half of the newly diagnosed patients will present a high-risk disease, defined as age at diagnosis higher to 18 months, metastatic stage and/or genetic background characterized by MYCN amplification. Despite intense multimodal treatment, prognosis for high-risk NBL remains dismal: half of patients will relapse, and long-term survival is poor^5,6^. Novel strategies are needed to better stratify patients ^7–9^, enabling earlier identification of those who are unlikely to respond to treatment and timely consideration of alternative therapeutic options^10–12^.

Tumor microenvironment (TME) has been identified as a critical determinant of cancer progression and therapeutic response^13^. In NBL, the limited efficacy of T-cell-based immunotherapies has been attributed to low mutational burden, reduced MHC class I expression, limited T-cell infiltration and an immunosuppressive myeloid compartment^14–17^. In particular, the presence of tumor-associated macrophages (TAMs) has been associated with aggressive disease and poor clinical outcomes ^17–19^. However, TAMs are highly heterogeneous, encompassing embryonically derived tissue-resident macrophages and monocyte-derived macrophages, both exhibiting distinct programs/states ^20^ depending on differentiation stage, microenvironmental cues, and anatomical location. Previous single-cell RNA-seq studies have described transcriptional heterogeneity among NBL-associated macrophages, including subsets associated with adverse clinical outcome expressing SPP1 and TREM2 or FOLR2 and HLA-DR^7–9^. Beyond tumor-derived signals, macrophage recruitment and polarization can be influenced by cancer-associated fibroblasts (CAFs), which regulate immune-cell behavior through cytokine secretion, growth factors and extracellular matrix (ECM) remodeling ^21^. In NBL, CAF and macrophage infiltration have both been associated with aggressive disease, and experimental studies have demonstrated their cooperative contribution to tumor growth and invasion ^22–24^. Nevertheless, the specific macrophage and fibroblast populations involved in these interactions, and how their spatial organization contributes to the establishment of tumor-supportive niches, remain poorly understood.

Because NBL is an embryonal tumor, its microenvironment develops in close association with fetal tissues and developmental programs. In physiological settings, the fetal microenvironment is characterized by immune tolerance, tissue remodeling, and coordinated immune interactions that support organogenesis^25^. In adult cancers, reactivation of such developmental programs within the TME, referred to as oncofetal (OF) reprogramming, has been shown to promote tumor growth, immune evasion, and therapy resistance^26,27^. This process frequently involves stromal and endothelial signals that reshape fibroblast and myeloid cell states. Although previous studies have implicated macrophage - fibroblast cooperation in NBL^22–24^, whether similar developmental stromal programs contribute to their interactions remains unknown. Moreover, despite recent advances in the spatial characterization of the NBL microenvironment^28,29^, the cellular organization and molecular signals underlying these stromal-myeloid interactions remain incompletely defined.

Here, we combined spatial transcriptomics, single-cell RNA-seq integration, and multiplex immunofluorescence to systematically dissect macrophage and fibroblast diversity and localization in NBL. We observed that macrophage subpopulations occupy distinct anatomical niches within the adrenal gland and tumor mass. Resident-like CD206⁺ macrophages preferentially accumulate in the adrenal cortex and fetal adrenal gland, whereas two putative monocyte-derived macrophage subsets, HMOX1⁺ and C1Q⁺ macrophages, populate intratumoral and stromal domains. Notably, high-risk tumors contained spatially enriched multicellular niches comprising C1Q⁺ macrophages, POSTN^+^ CAFs displaying oncofetal features, and endothelial cells. Cell-cell communication analyses identified candidate developmental signals potentially involved in POSTN^+^ CAF activation, while functional experiments demonstrated that neuroblastoma-derived factors induce POSTN^+^ CAF-associated transcriptional programs and alter fibroblast secretion of myeloid-regulatory factors. Finally, analysis of an independent NBL cohort^16^ revealed that increased POSTN^+^ CAF proportion correlates with worse event-free survival, independently of MYCN amplification. Together, our study provides a high-resolution cartography of the immune and stromal architecture of neuroblastoma and reveals a previously unresolved oncofetal stromal-myeloid niche associated with high-risk NBL, highlighting these interactions as a potential contributor to disease progression.

## Results

### Single-cell atlas reveals the developmental origin and transcriptional identity of macrophage states

To dissect the TME populations of neuroblastoma and define their transcriptional identity in a developmental context, we integrated publicly available single-cell RNA-seq datasets^8,30–34^ of fetal and NBL adrenal glands (**Figure 1A**, **Figure S1A**). This meta-analysis comprised 74 samples, including 13 fetal adrenal glands and 61 NBL samples spanning diverse clinical presentations from mostly primary adrenal gland tumors; 12 low-risk (LR), 6 intermediate-risk (IR) and 43 high-risk (HR) tumors (**Figure S1B**, **Table S1**). After unified quality control, 355,526 cells were retained and integrated using Harmony^35^ followed by dimension reduction, clustering, and annotation based on canonical cell-type markers and differentially expressed genes (DEGs) (**Figure S1C-E**, **Tables S2**). As expected, fetal adrenal samples were dominated by adrenal cortical cells, whereas tumor samples were largely composed of neuroendocrine/tumor cells (**Figure S1B**). To achieve high-resolution annotation of the atlas, each major lineage, immune, stromal and neuroendocrine, was subsequently subclustered, re-integrated and re-annotated (**Figure 1B**, **1E** and **1I**), as detailed below.

**Figure 1.**
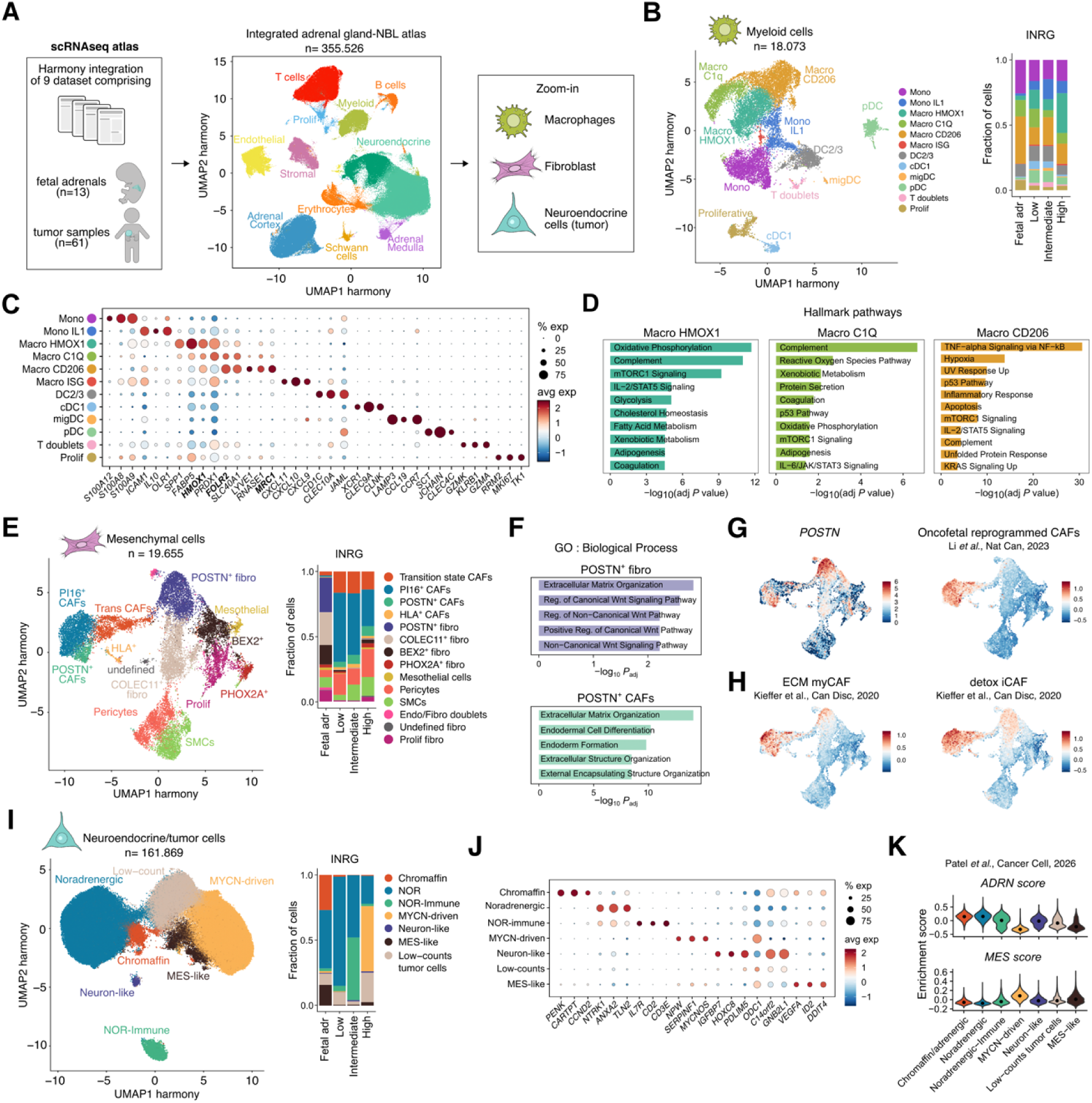
Integration of public datasets of fetal and neuroblastoma adrenal glands reveals oncofetal instructions on fibroblasts. (A) Scheme and UMAP embedding of integrated NBL atlas with first level annotations. (B) UMAP embedding of myeloid cells and proportion of sub-clusters per tissue and risk groups. (C) Heatmap of top 3 DEGs per myeloid cluster. (D) GO Biological process enriched in the three main macrophage subsets. (E) UMAP embedding of stromal cells and proportion of sub-clusters per tissue and risk groups. (F) GO Biological process enriched in POSTN-expressing stromal clusters. (G) POSTN expression and oncofetal-reprogrammed CAFs signature enrichment on stromal cells. (H) Signature enrichment of myofibroblast and inflammatory CAFs. (I) UMAP embedding of neuroendocrine cells and proportion of sub-clusters per tissue and risk groups. (J) Heatmap of top 3 DEGs per neuroendocrine cluster. (K) Signature enrichment of adrenal (ADRN) and mesenchymal (MES) signatures.

Although NBL is considered an immunologically cold tumor, it exhibits substantial immune cell infiltration. To study the immune cell composition (**Figure S2A**), we first analyzed classical lineage markers (**Figure S2B** and **S2C**) that allowed us to distinguish lymphoid (expressing *CD3*, *GNLY* and *MS4A1*) from myeloid (expressing *HLA-DRA*, *C1QC* and *CLEC10A*) lineage. Myeloid populations were present in both tissues, whereas lymphoid cells were scarce in fetal samples at the developmental stages analyzed (**Figure S2A**). Among the lymphoid cells, we observed a low proportion of B cells compared to T cells and minimal variation across risk groups. T cells comprised CD4^+^, CD8^+^ and tissue-resident subsets, with decreased proportion in high-risk NBL (**Figure S2A**). Importantly, stratification by clinical risk revealed an increased abundance of myeloid cells in HR NBL, supporting a central role for myeloid cells in shaping an immunosuppressive tumor microenvironment.

We next resolved macrophage diversity and developmental origin at single-cell resolution. We observed three macrophage populations along with monocytes, an intermediate mono/macro cluster and dendritic cells (cDC1, DC2/3, migDC and pDC) (**Figure 1B**). These populations were present in both healthy fetal adrenal gland and tumor samples at different proportions (**Figure 1B**). Monocytes expressed *S100A8/9/12*, *VCAN* and *FCN1* (Figure 1C). Mono IL1 cells were defined by expression of IL1-related genes, including *INSIG1*, *OLR1*, *IL10*. Among macrophages, Macro HMOX1 subset expressed *SPP1*, *FABP5* and *HMOX1* and was enriched for metabolic pathways, including glycolysis, cholesterol homeostasis and fatty acid metabolism (**Figure 1D**). The Macro CD206 subset expressed *LYVE1*, *RNASE1* and *MRC1* (encoding for CD206), and was enriched for pathways related to inflammatory response such as TNFα signaling. Finally, Macro C1Q cluster displayed intermediate transcriptional features between these populations and was enriched for complement genes (*C1QA/B/C*) and stress-response pathways (**Figure 1C** and **1D**). Notably, these clusters corresponded to macrophage subpopulations identified in an integrated myeloid cells compendium from adult health and disease^20^ (**Figure S2D**), indicating that macrophage heterogeneity is already established during fetal and early postnatal stages. Together, these data support a close relationship between the myeloid cell types present in NBL and fetal adrenal glands, suggesting the persistence of developmental programs during tumorigenesis.

To infer the ontogeny of these macrophage subsets, we measured the enrichment of signatures from monocytes cultured *in vitro* at several differentiation time points described previously^36^. The earliest signature at 0 hours matched monocytes, and then 3, 9, 24 and 48 hours projected along Mono IL1, Macro HMOX1 and Macro C1Q, but not on Macro CD206 (**Figure 2SE**). This analysis suggested that Mono IL1 is an intermediate population between monocytes and macrophages, which matches a previously described ICAM1^+^ population in glioblastoma and pancreatic cancer^37,38^, giving rise to monocyte-derived macrophages expressing *HMOX1* and *C1Q*. In contrast, Macro CD206 aligned with fetal adrenal resident-embryonically derived macrophages, consistent with their increased proportion in the fetal adrenal gland (**Figure 1B**).

**Figure 2.**
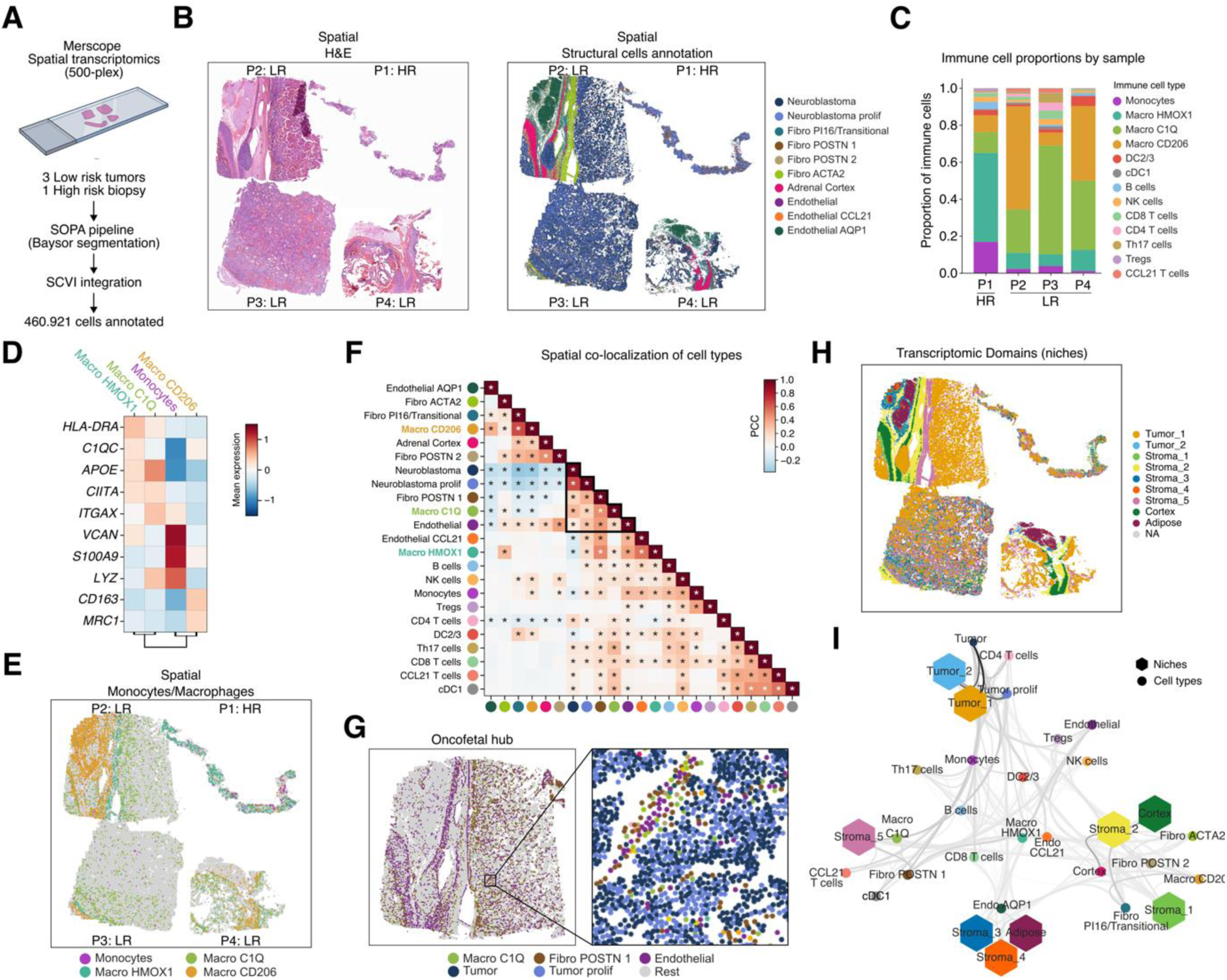
Spatial transcriptomic analysis of neuroblastoma biopsies. **(A)** Merscope spatial analysis pipeline. **(B)** Annotated NBL samples in spatial coordinates showing structural cell types. H&E staining of a sequential slide is shown in the left. P1 is a high-risk needle biopsy while P2-P4 are whole-tumor surgical resections of low-risk patients. **(C)** Proportion of immune cells per sample. **(D)** Heatmap of selected differentially-expressed genes (DEGs) in macrophage clusters. Hierarchical clustering of populations. **(E)** Annotated NBL samples in spatial coordinates showing macrophages populations. **(F)** Spatial density correlations between all cell types. **(G)** Annotated NBL sample (P2) in spatial coordinates showing oncofetal hubs formed by Macro C1Q, Fibro POSTN 1 and Endothelial cells. **(H)** Annotated transcriptional domains calculated with NOVAE. **(I)** Hierarchical clustering of hallmark gene sets scores per transcriptomic niche. **(J)** Cell-type-Niche network of the distance between cell populations and transcriptional domains.

Finally, to validate these transcriptionally-defined macrophage states at the protein level, we designed a flow cytometry panel to gate the three main macrophage populations based on surface markers highly expressed in tumor samples from the scRNA-seq atlas (**Figure S2F**). After gating on macrophages using CD88 and CD163, we identified monocytes expressing high levels of CD11b and CCR2, a CD206-expressing macrophage population and a CD9-expressing macrophage subset (used as a surrogate of HMOX1). Finally, the Macro C1Q were defined within CD206^-^CD9^-^ cells by co-expression of CD163 and FOLR2 (**Figure S2G**). These data confirm the presence of transcriptionally and phenotypically distinct macrophage subpopulations in NBL.

### Single-cell analysis reveals oncofetal stromal reprogramming in the neuroblastoma microenvironment

We next investigated the stromal compartment of the integrated atlas and identified distinct mesenchymal populations displaying a clear segregation between fetal adrenal and neuroblastoma tissues, with smooth muscle cells (SMCs) and pericytes representing the main populations shared between both conditions (**Figure 1E**, **Figure S3A**). Within the fetal adrenal gland, we identified two major fibroblast populations: COLEC11⁺ fibroblasts, enriched in pathways associated with elastic fiber assembly, and POSTN⁺ fibroblasts, displaying enrichment in Wnt signaling pathways involved in embryonic development^39^ (**Figure 1F**, **Figure S3B-D**). In contrast, neuroblastoma samples contained four major cancer-associated fibroblast (CAF) populations with distinct transcriptional programs. Transitional CAFs were enriched in extracellular matrix (ECM) organization pathways, PI16⁺ CAFs in pathways associated with cell migration and angiogenesis, POSTN⁺ CAFs in ECM organization and developmental processes, and HLA⁺ CAFs in antigen processing and presentation pathways (**Figure S3B-D**).

Among these populations, POSTN⁺ CAFs were particularly interesting given that they have been identified in several adult malignancies, including breast and lung cancers, where they have been associated with immunosuppressive microenvironments and reduced responses to immunotherapy ^26,40–42^. Moreover, POSTN⁺ CAFs have been shown to reactivate fetal stromal programs in hepatocellular (HCC) carcinoma TME, a phenomenon commonly referred to as oncofetal reprogramming^25^. Indeed, *POSTN* expression was detected in both fetal adrenal fibroblasts and tumor-associated CAFs (**Figure 1G**, left), Moreover, the signature of oncofetal reprogrammed fibroblasts was enriched in NBL POSTN^+^ CAFs (**Figure 1G**, right). These observations raise the possibility that similar developmental programs may contribute to the organization of the neuroblastoma TME. Moreover, POSTN^+^ CAFs were enriched in an ECM-myCAF signature previously described in breast cancer^43^, whereas PI16^+^ CAFs displayed enrichment in a detoxification-associated inflammatory CAF (detox-iCAF) signature (**Figure 1H**). *PI16* expression has been associated with a universal fibroblast program that may give rise to specialized fibroblasts states^44^. Finally, we designed a flow cytometry panel to phenotypically validate these fibroblast populations. After gating CAFs as non-immune, non-endothelial and non-tumor cells (CD45^-^ CD31^-^Epcam^-^GD2^-^) expressing CD29 and/or FAP, we identified a PI16^+^ subset, and from PI16^-^ two subsets expressing CD29^+^ or FAP^+^ (**Figure S3E**). Together, these observations suggest that neuroblastoma CAFs display distinct differentiation-associated programs, with POSTN^+^ CAFs exhibiting features consistent with an oncofetal stromal phenotype. However, whether PI16^+^ CAFs represent precursors of POSTN^+^ CAFs remains to be established.

Oncofetal reprogramming of stromal compartments has been shown to shape immunosuppressive tumor niches in other cancers. In HCC, POSTN^+^ extracellular matrix-producing CAFs form a central signaling hub that interacts with FOLR2^+^ macrophages and PLVAP^+^ endothelial cells, promoting tumor progression and limiting responses to immunotherapy^26^. Given the potential contribution of endothelial cells to these oncofetal niches, we next examined endothelial heterogeneity within the integrated atlas. Endothelial cells were relatively underrepresented in tumor biopsies compared with fetal adrenal samples (**Figure S3F**), although several populations expressed canonical endothelial markers, including *PECAM1* and *CD9* (**Figure S3G** and **S3H**). Notably, *PLVAP* expression was higher in tumor-associated endothelial cells than in their fetal adrenal counterparts (**Figure S3I**). We further identified three endothelial clusters (4, 6 and 7) that were preferentially represented in tumor samples (**Figure S3E**) and expressed *NRP1*, *KDR* (encoding VEGFR2), and *PLVAP* (**Figure S3H**). Interestingly, PLVAP⁺/NRP1⁺ endothelial cells have previously been implicated in macrophage seeding during murine fetal liver development^45^. Although their functional role in neuroblastoma remains unknown, these findings identify tumor-associated endothelial populations expressing genes implicated in developmental vascular-myeloid interactions, potentially contributing to the establishment of a tumor-supportive stromal microenvironment.

### Neuroblastoma single-cell atlas links tumor cells states to fetal adrenal development

In neuroblastoma, it has been described an intratumor and interpatient heterogeneity with mainly two cell states, adrenal (ADRN) and mesenchymal (MES) tumor cells. To better understand this heterogeneity, we analyzed neuroendocrine cells, which included both tumor cells and normal fetal adrenal medullary populations (**Figure 1I**). To prevent sub-clustering driven by cell cycle state, proliferative genes were regressed out prior to UMAP embedding and clustering, resulting in comparable proportions of G2/M-phase cells across clusters (**Figure S4A**). Chromaffin/adrenergic cells, largely derived from fetal adrenal glands, were characterized by expression of *CHGA*, *PENK*, and *PNMT* (**Figure 1J**, **Table S2**). Noradrenergic cells expressed canonical catecholamine biosynthesis genes such as *TH* and *DBH*. A distinct cluster of MYCN-driven tumor cells, enriched in HR NBL samples, displayed elevated expression of MYCN target genes and pathways associated with ATP biosynthesis (**Figure S4B**). The mesenchymal-like (MES-like) cluster exhibited reduced proliferative activity (**Figure S4A**). We also identified a noradrenergic-like cluster expressing immune-related genes including *CD3E/D*, *IL7R* and *CCL5*, which could correspond to doublets of tumor and immune cells or to a previously reported immunogenic tumor cell state transitioning between adrenergic and mesenchymal NBL^46^. Finally, we calculated the enrichment of recently published signatures ^29^ of ADRN and MES states. MES signature was enriched in the MYCN-driven and MES-like clusters, consistent with their prevalence in high-risk patients, while the other clusters were enriched in ADRN signature (**Figure 1K**).

To distinguish malignant from non-malignant neuroendocrine populations, we performed copy number variation (CNV) inference using inferCNVpy. In the integrated atlas, malignant cells were predominantly confined to neuroendocrine and adrenal medulla clusters, whereas stromal compartments lacked inferred CNV alterations (**Figure S4C**). Within the neuroendocrine lineage, chromaffin/adrenergic and neuron-like clusters contained a substantially lower fraction of malignant cells (around 25%) compared to other neuroendocrine clusters (>50%), indicating these populations likely represent non-malignant or normal developmental cell states. Given the proposed developmental origins of neuroblastoma from Schwann cell precursors (SCPs) and sympathoadrenal progenitors ^1,33,47^, we projected the original fetal cell annotation from Kildisiute *et al,*^33^ onto our integrated atlas. SCPs co-localized with Schwann cells, chromaffin cells aligned with our chromaffin/adrenergic cluster, sympathoblasts mapped to the noradrenergic cluster, and bridge cells, that represent a transitional cluster between a noradrenergic and a mesenchymal/undifferentiated tumor cell state, did not localize to any discrete cluster (**Figure S4E**). Together, these findings support a close relationship between neuroblastoma tumor states and fetal sympathoadrenal developmental programs.

### NBL macrophage populations are spatially-segregated across tumor compartments

To characterize the spatial organization of macrophages and fibroblast in the NBL TME, we profiled whole-section neuroblastoma samples using spatial transcriptomics, including three low-risk surgical resections and we also included one high-risk needle biopsy (**Figure 2A**, patients P1-4 on **Table S3**). Segmentation and subsequent data processing were performed with SOPA ^48^. Initially, cells from all samples were integrated and clustered to define major cell types (**Figure S5A** and **S5B**), such as tumor, cortical, mesenchymal, endothelial cells (**Figure S5C** and **S5D**) and immune cells (**Figure S5E** and **S5G**). Then, we subclustered each population to finely annotate all cells (**Figure 2B**, right) based on the correlation of expression profiles of the clusters between spatial transcriptomic and the single cell atlas (**Figure S6A**). Full annotated spatial plot shows cell type localization correlating with the tissue architecture as shown by the H&E staining of a sequential tissue slide (**Figure 2B**). The proportions of immune cells by patients confirmed that macrophages are the major immune cell type in NBL ( **Figure 2C**).

To define macrophage transcriptional states, we subclustered monocytes/macrophages from the remaining immune cells (**Figure S5G**). We found 4 clusters: three corresponding to macrophage subpopulations and one to monocytes. Among these, two clusters expressed different levels of *HLA-DR*, *C1Q* and *APOE*, whereas Macro CD206 expressed *CD163* and *MRC1* (**Figure 2D**). Correlation analysis with the atlas clusters highlighted a strong correspondence between the Monocyte population in both datasets, while a moderate correlation was observed between the Macro HMOX1 and Macro C1Q (**Figure S6A**). Interestingly, the spatial projection of these clusters revealed distinct anatomical segregation (**Figure 2E**). Macro HMOX1 and C1Q restricted to intra-tumoral and stromal niches, whereas Macro CD206 almost exclusively enriched near and in the adrenal cortex (**Figure 2E**). To quantify these observations, we performed a neighborhood enrichment analysis by spatial correlation (**Figure 2F**). Monocytes and Macro HMOX1 co-localized exclusively with proliferative tumor cells, while Macro C1Q spatially correlated with tumor cells regardless of their proliferative capacity. In contrast, Macro CD206 correlated negatively with both tumor clusters, but formed a striking neighborhood with fibroblast clusters (**Figure 2F**). We also identified the presence of organized immune hubs characterized by the co-localization of dendritic cells, CD4^+^ and CD8^+^ T cells accompanied by Macro C1Q macrophages (**Figure 2F**). The analysis confirmed that macrophage subsets occupy distinct interaction zones. Moreover, these data demonstrate that the NBL microenvironment is not uniformly immunosuppressive but instead organized into anatomically distinct macrophage niches that may underlie local immuno-suppression of the TME.

### Spatial transcriptomics reveals interaction of POSTN fibroblasts with C1Q macrophages

We then explored the data to understand which macrophage subsets were in proximity of POSTN^+^ CAFs. We found two clusters highly correlated with POSTN CAFs (**Figure S6A**), that we named Fibro POSTN 1 and Fibro POSTN 2. The neighborhood enrichment analysis revealed that tumor cells were in close proximity with Macro C1Q, Fibro POSTN 1 and endothelial cells (**Figure 2F**, highlighted cluster and **Figure 2G**). The cell type composition of this neighborhood corresponds with the previously described oncofetal hub in hepatocellular carcinoma^26^.

To determine spatial niches beyond cell types, we performed NOVAE ^49^ domain calculations and identified 9 transcriptomic niches (**Figure 2H**), which were named according to the structural cell type most enriched within each niche (**Figure S5H**), resulting in tumor, stromal, adrenal cortex and adipose niches. The analysis unraveled a clear separation between tumor, stromal and cortical regions, each enriched for distinct immune and non-immune populations (**Figure S5H**). Hierarchical clustering of the hallmark gene set scores reveals domain-specific functional programs (**Figure S5I**). Tumor niches show enrichment of proliferation-related signatures (e.g., E2F targets, G2M checkpoint), while stromal and adipose regions are enriched for hypoxia, oxidative metabolism and adipogenesis. Epithelial-mesenchymal transition (EMT) enrichment was observed in certain stromal domains, indicating potential invasion or remodeling activity (**Figure S5I**). We performed a network inference between niches and cell types which confirmed the presence a stromal niche “Stromal_5” formed by Macro C1Q and Fibro POSTN 1. This niche also contained cDC1 and CCL21-expressing T cells, suggesting a role of this neighborhood on tumor immunity. All together, these findings support the interaction of fetal-like stromal population and a specific macrophage subset (Macro C1Q) in the TME of adrenal NBL.

### High-plex imaging validates the molecular identity and spatial segregation of macrophage subsets

To validate the macrophage and fibroblast states identified in our previous analysis and evaluate differences across risk groups, we performed high-dimensional multiplex imaging using the MACSima platform^50^ on matched tumor sections, including 4 low-risk samples, 5 high-risk samples, and 4 fetal adrenal glands. A 62-antibody panel covering immune, stromal, and tumor markers was used to phenotype cells in situ (**Figure 3A**, **Figure S7A**). Samples were processed using the SOPA pipeline^48^, including cell segmentation performed with cellpose based on DAPI staining and followed by single-cell quantification of marker expression. Then, cell annotation was performed using a gating strategy (**Figure S7B**) of markers that were specific to each population in the single-cell atlas (**Figure S8A**). Macrophages were gated as cells expressing CD163 and/or CD68, and subsets were subsequently identified based on CD206 or HMOX1 expression. From the double negative cells, we gated monocytes as S100A9^+^ cells, and finally, Macro C1Q were gated based on CD163 and CD68 co-expression (**Figure S7B**). To validate this strategy, we systematically compared to the spatial transcriptomic data that was acquired in sequential slides of the same patients (Patients 1 to 4 in **Figure S9A**). For instance, we show a representative image of an area of a low-risk surgical resection containing tumor cells (Tyrosine Hydroxylase, TH, in red) next to the adrenal cortex (steroidogenic factor 1, SF-1, in orange) (**Figure 3B**). Comparison of the annotation of macrophage subsets in the imaging (**Figure 3C**) and the transcriptomic data (**Figure 3D**) confirm that intra-tumoral macrophages correspond to both Macro HMOX1 and Macro C1Q, whereas Macro CD206 cells were predominantly localized to the adrenal cortex and stromal layer. This data validates our approach and enabled the spatial identification of three phenotypically distinct macrophage populations: CD206⁺ tissue-resident macrophages, and two monocyte-derived subsets: HMOX1⁺ macrophages and C1Q⁺ macrophages (CD163⁺CD68 ⁺), consistent with both spatial and single-cell transcriptomic analysis (**Figure 3E**). Together, these multimodal data demonstrate that macrophage states in NBL are spatially partitioned and phenotypically distinct.

**Figure 3.**
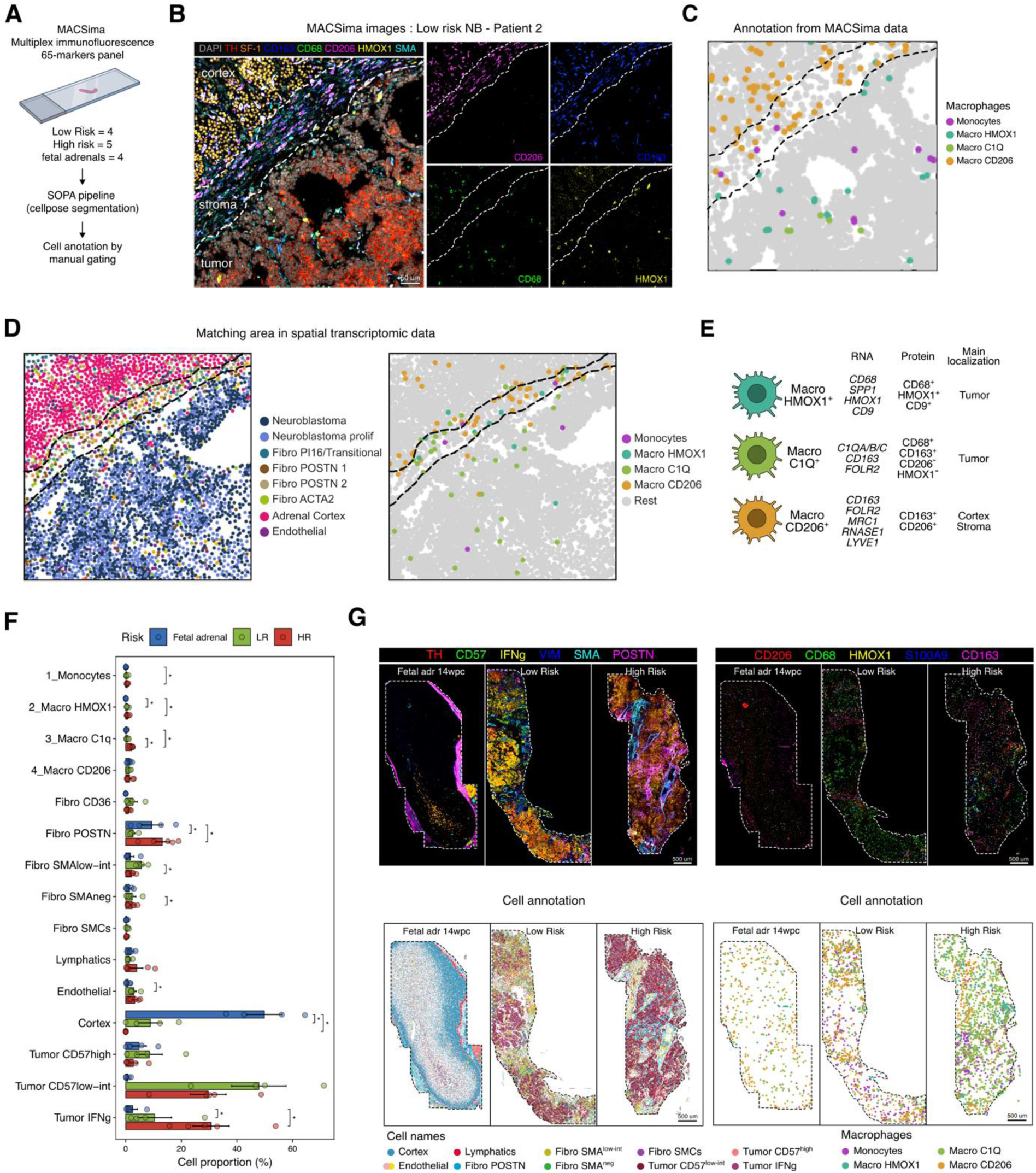
Multiplex imaging recapitulates cell-transcriptional states of NBL and fetal adrenal gland. **(A)** Multiplex imaging experiment pipeline. **(B)** Multiplex immunofluorescence images of a representative are in the tumor border of a low-risk section (P2 in Figure 2). Macrophage markers are shown in the right. Scale bar = 50 µm. **(C)** Cell annotation after gating strategy (shown in Figure S7B) in the same area as **(B)**. **(D)** Cell annotation in a matching area to **(B)** in the spatial transcriptomic data. Sequential sections were analyzed. Left, structural cell types. Right, macrophage populations. **(E)** Macrophage subpopulations correlation with RNA and protein key markers. **(F)** Proportions of manually-gated cell types aggregated per risk/tissue groups. Bars represent the median. Dots represent individual patients. Pairwise group comparisons were performed using two-sided Welch’s t-tests (unequal variances assumed); *P < 0.05, **P < 0.01, ***P < 0.001. **(G)** Representative images of w hole regions of interest (ROIs) of multiplex imaging experiment from fetal adrenal gland, low-risk needle biopsy and high-risk needle biopsy, depicting tumor markers (TH, CD57 and IFNγ) and fibroblast markers (SMA, VIM and POSTN) and macrophage markers (right, CD206, CD68, HMOX1, S100A9 and CD163). Scale bar = 500 µm. Dow n, full cell annotation and macrophages subsets are shown.

### POSTN⁺ fibroblasts and C1Q⁺ macrophages are expanded in high-risk neuroblastoma

Having established the spatial organization of macrophage subsets, we next asked whether specific macrophage and stromal populations were differentially represented according to clinical risk (**Figure S10A**). Interestingly, among all cell types, C1Q^+^ macrophage and POSTN^+^ fibroblast subpopulations displayed significant proportional changes both being enriched in HR tumors (**Figure 3F**). Interestingly, POSTN⁺ fibroblast constituted the dominant stromal population in fetal adrenal glands and in HR NBL, whereas they remained comparatively scarce in LR tumors (**Figure 3F**). On the other hand, the proportion of SMA^low-int^ fibroblast was increased on LR samples compared to all the other conditions. Fibro SMA^low-int^ may correspond to both PI16^+^ and Transitional CAFs on the single cell atlas according to SMA expression level (**Figure S3D** and **Figure S8A**), supporting the notion that they might correspond to the precursors of POSTN^+^ fibroblasts. Regarding the clinical features, MYCN amplification is sufficient to define a high-risk disease, making it important to separate HR patients in MYCN-amplified (MYCN-A) and MYCN-non-amplified (MYCN-NA). To address this, we evaluated the proportion of relevant cell types across these clinical groups (**Figure S10B**). Even though there were not enough replicates for MYCN-A patients, we observe that the increase on Macro C1Q and Fibro POSTN proportions trend to be independent of MYCN amplification. While, as expected, T cells proportions were decreased in MYCN-A neuroblastoma. Moreover, visualization of whole-section fetal adrenal gland, and LR and HR needle biopsies of NBL adrenal glands, validated the spatial segregation of macrophage subsets (**Figure 3G**) in all tissue types and highlights their increased density on HR samples. The enrichment of this macrophage subset and a fibroblast population undergoing a oncofetal reprograming in high-risk NBL led us to investigate further the interactions between these cells.

### High-risk neuroblastoma is enriched in POSTN⁺ fibroblast-C1Q⁺ macrophage-endothelial niches

To evaluate whether POSTN⁺ fibroblasts may contribute to an immunosuppressive microenvironment in HR neuroblastoma, we first examined their spatial relationships with macrophage populations across risk groups. Nearest-neighbor distances analysis using squidpy ^52^ showed that POSTN⁺ fibroblasts were significantly closer to C1Q^+^ macrophages in HR samples compared to LR tumors (**Figure 4A**). Consistently, multiplex imaging revealed CD163^+^CD68^+^ macrophages, corresponding to the C1Q^+^ macrophage population, interspersed within POSTN⁺ fibroblast-rich regions of neuroblastoma tissues (**Figure 4B**). We next performed spatial enrichment analysis using QUICHE ^51^ (QUantitative InterCellular nicHe Enrichment) on the annotated multiplex imaging data to identify cellular neighborhoods differentially enriched across conditions. HR tumors were enriched in niches containing both C1Q^+^ macrophages and POSTN⁺ fibroblasts, whereas in LR samples, POSTN^+^ fibroblasts primarily co-occurred with tumor cells and showed limited association with immune cells (**Figure 4C**). Notably, the most strongly HR-enriched neighborhoods comprised C1Q⁺ macrophages, POSTN⁺ fibroblasts, and endothelial cells (**Figure 4C**). This configuration closely resembles oncofetal hubs described in HCC, characterized by interactions between FOLR2⁺ macrophages, POSTN⁺ fibroblasts and PLVAP⁺ endothelial cells^26^. To further explore this similarity, we compared the C1Q^+^ macrophage transcriptional signature identified in our single-cell atlas with the top 25 differentially expressed genes defining two FOLR2^+^ macrophage populations reported by Li *et al*,^26^. This analysis revealed 16 shared genes, including *C1QA*, *APOE*, *FOLR2*, and *CD63*, supporting transcriptional similarities between these macrophage populations (**Figure S11A**). Multiplex imaging further confirmed the spatial association of CD163^+^CD68^+^ macrophages, POSTN^+^ fibroblasts, and CD31^+^ endothelial structures in HR tumors, irrespective of MYCN amplification status (**Figure 4D**).

**Figure 4.**
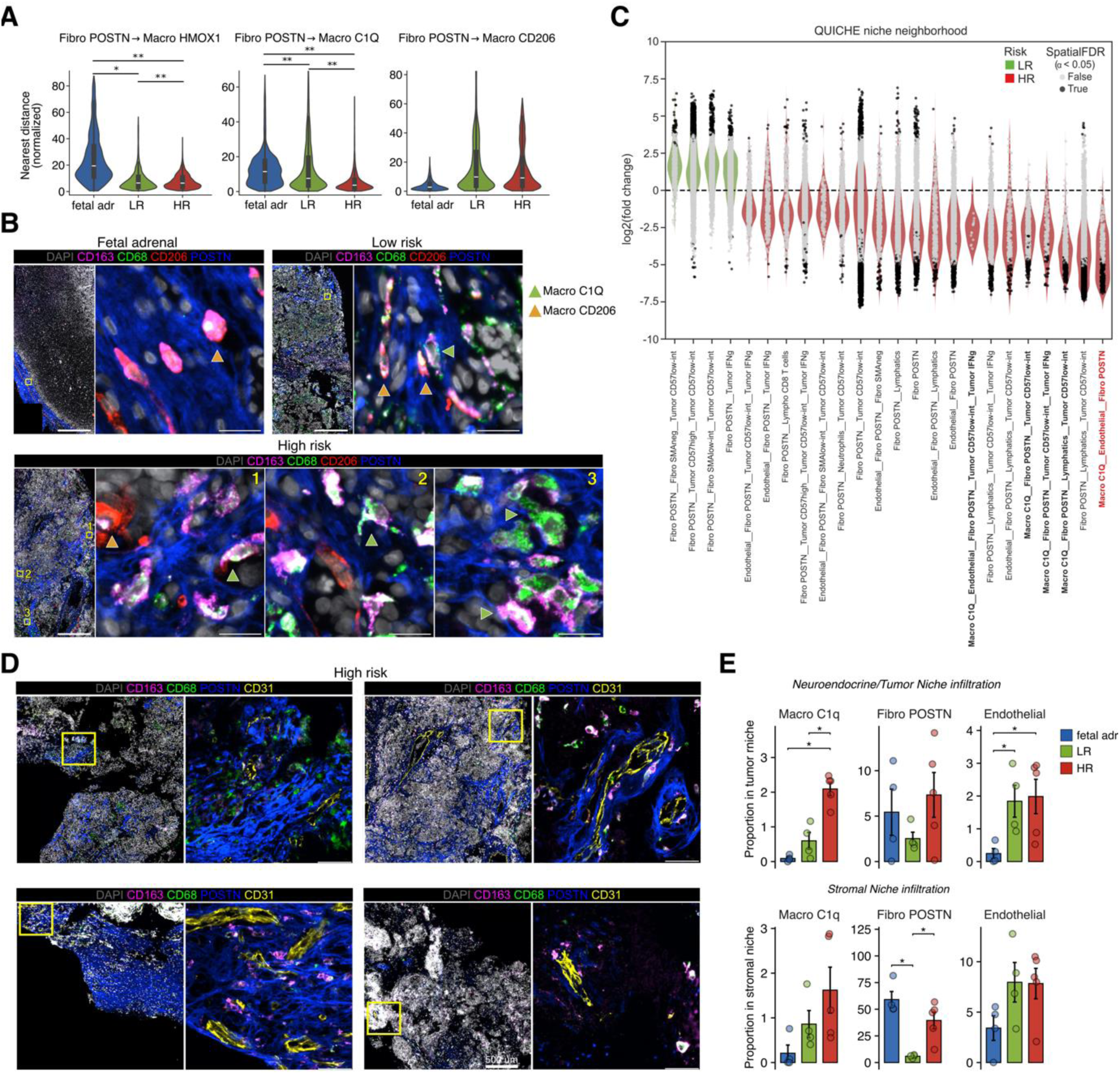
Spatial organization of POSTN⁺ fibroblast and macrophage niches in fetal and NBL adrenal gland. **(A)** Violin plots of the distribution of nearest-neighbor distances from POSTN⁺ fibroblasts to macrophage subsets. Each violin represents pooled cell-level distances. Inner boxes indicate the median and interquartile range. Statistical comparisons w ere performed on per-sample median distances using tw o-sided Mann-Whitney U tests. P values w ere adjusted using Benjamini-Hochberg FDR; * q<0.05, ** q<0.01, *** q<0.001. **(B)** Representative multiplexed immunofluorescence images from fetal adrenal, LR, and HR neuroblastoma samples illustrating spatial interactions betw een POSTN⁺ fibroblasts and macrophage subsets. Arrowheads indicate examples of C1Q⁺ (CD163 and CD68) and CD206⁺ (CD163 and CD206) macrophages near POSTN⁺ fibroblasts (in blue). Zoom-out scale bars represent 500 µm. Zoom-in scale bars represent 20 µm. **(C)** Niche enrichment analysis performed with QUICHE^51^. Relative enrichment or depletion of spatial neighborhoods containing POSTN⁺ fibroblasts in LR (green) versus HR (red) NBL. Panel displays the log2 fold-change for each niche. Points are colored according to spatial false discovery rate (spatial FDR < 0.05). **(D)** Representative multiplexed immunofluorescence images of HR neuroblastoma samples illustrating spatial interactions between POSTN⁺ fibroblasts, C1Q macrophage and endothelial cells. Zoom-out scale bars represent 500 µm. Zoom-in scale bars represent 100 µm. **(E)** Cell ratio per domain (tumor and stromal) aggregated per risk groups. Bars represent the median. Dots represent individual patients. Pairwise group comparisons were performed using two-sided Welch’s t-tests (unequal variances assumed); *P < 0.05, **P < 0.01, ***P < 0.001.

To further characterize the spatial organization of these cells, we next defined major tissue structural domains based on the spatial distribution of tumor, stromal, immune, endothelial, and adrenal cortical cells (**Figure S11B**). We then quantified the enrichment of individual cell populations within tumor and stromal domains across fetal adrenal, LR, and HR samples. C1Q⁺ macrophages were more abundant within stromal regions of HR compared with LR tumors (**Figure 4E**). Similarly, POSTN⁺ fibroblasts represented a prominent component of the fetal adrenal and HR stromal compartments, with significantly higher proportions than in LR tumors (**Figure 4E**). In contrast, endothelial cell proportions did not differ significantly between LR and HR tumors within either domain, suggesting that the enrichment of these multicellular neighborhoods is not simply explained by changes in endothelial cell abundance.

Together, these findings identify spatially organized niches comprising POSTN⁺ fibroblasts, C1Q⁺ macrophages, and endothelial cells in HR neuroblastoma, displaying cellular and transcriptional similarities to oncofetal stromal niches described in other malignancies. We therefore sought to investigate the signaling interactions that may contribute to the organization and maintenance of these stromal-myeloid niches.

### POSTN⁺ fibroblasts shape macrophage recruitment and differentiation through CSF-1 and TIMP1

Gene programs active in POSTN⁺ fibroblasts included pathways involved in matrix remodeling, immune exclusion, and TGF-β signaling (**Figure 1F**). To investigate how POSTN⁺ fibroblasts might influence macrophage states, we inferred cell-cell communication networks from the single cell atlas using NicheNet. Ligand prioritization identified *CSF1* as the highest-ranked candidate ligand mediating interactions between fibroblasts and C1Q⁺ macrophages. *CSF1* expression was higher in POSTN^+^ fibroblasts than in other fibroblast populations (**Figure 5A**) and was increased in high-risk compared to LR tumors (**Figure 5B**). *CSF1* encodes for macrophage colony-stimulating factor (M-CSF), a key cytokine regulating macrophage survival and differentiation through CSF-1R signaling^53^. These findings suggest a potential signaling axis contributing to the recruitment, differentiation and/or maintenance of C1Q^+^ macrophages. Additionally, *CSF1* was also a predicted ligand from POSTN⁺ fibroblasts to CD206^+^ macrophages although with lower activity compared to other predicted ligands such as *IL1A/B* (**Figure S12A**).

**Figure 5.**
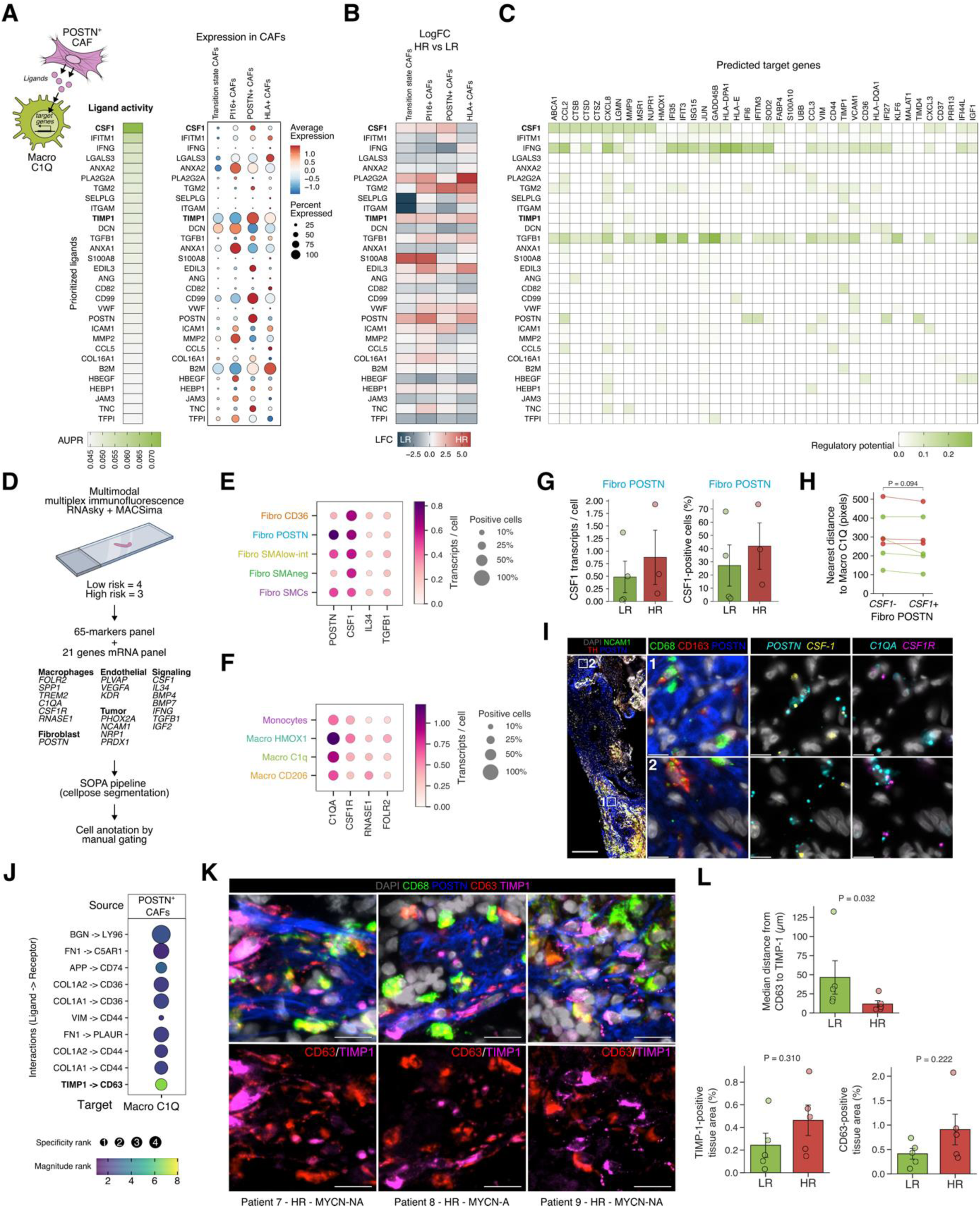
POSTN⁺ fibroblasts shape macrophage recruitment and differentiation through CSF-1 and TIMP-1. **(A-C)** NicheNet ligand activity analysis identifying fibroblast-derived ligands predicted to regulate gene expression in C1Q⁺ macrophages in the single-cell atlas. **(A)** Left, top-ranked prioritized ligands derived from POSTN⁺ CAFs w hich receptors are expressed on C1Q macrophages. Right, dot plot showing expression of top prioritized ligands across CAF subsets. **(B)** Differential expression (LFC, log fold change) of prioritized ligand betw een low - and high-risk samples (positive fold change is more expressed on HR). **(C)** Active ligand-receptor network. Regulatory potential of inferred ligand-receptor interactions. **(D-I)** RNAsky analysis. **(D)** Experimental workflow. **(E-F)** Dot plots showing the expression of selected genes across gated fibroblasts **(E)** and macrophage **(F)** populations. Dot size represents the percentage of cells with detectable expression of each gene, and color intensity indicates the mean number of transcripts per cell. Both metrics were calculated per patient and subsequently averaged across patients to ensure equal contribution of each individual, irrespective of cell abundance. **(G)** Mean number of CSF1 transcripts per cell and the percentage of CSF1-positive cells per patient. Bar plots represent the mean ± SEM across independent patients. **(H)** Distance from CSF1-positive and CSF1-negative POSTN^+^ fibroblast to the nearest C1Q^+^ macrophage. Each dot represents a patient, colored by risk. P value was calculated using a two-sided paired t-test. **(I)** Representative protein (left) and transcripts (right, gene names in italics) images of a high-risk NBL. Scale bars, 500 µm (overview) and 20 µm (magnified view ). ( **J)** Top 10 inferred interactions from LIANA interactome analysis of the single-cell atlas between POSTN⁺ CAFs and C1Q+ macrophages. **(K)** Representative multiplexed immunofluorescence images of high-risk NBL samples illustrating spatial proximity of TIMP-1 and CD63 in POSTN+ fibroblast-macrophage hubs. Scale bar represents 20 µm. **(L)** Quantification of the median distance from CD63-positive pixels to the nearest TIMP-1-positive pixel and the percentage of tissue area occupied by each marker, stratified by risk group. Bar plots represent the mean ± SEM across independent patients. Statistical comparisons between low-risk and high-risk were performed using a two-sided Mann-Whitney U test.

To further investigate the spatial association of *CSF1*-expressing fibroblasts and macrophages, we performed multimodal spatial analysis combining high-plex protein and mRNA MACSima-based imaging on 4 low-risk and 3 high-risk tumor samples (RNAsky, **Figure 5D** and **Table S3**). Samples were processed and annotated as previously described using a manual gating strategy (**Figure S7B**), and subsequently RNA transcripts were aggregated per cell. Scaled RNA expression profile across populations was consistent with protein-based cell annotations (**Figure S12B**). We observed that POSTN^+^ fibroblasts expressed *CSF1*, although its expression was also detected in the others fibroblast populations (**Figure 5E**). Conversely, C1Q^+^ macrophages exhibited high *CSF1R* transcript abundance (**Figure 5F**), suggesting their potential responsiveness to CSF1 signaling. We also observe a trend toward higher *CSF1* expression in POSTN^+^ fibroblasts from HR neuroblastoma (**Figure 5G**). Finally, we classified POSTN fibroblast as *CSF1*^+^ and *CSF1*^-^ and quantified their nearest-neighbor distances to C1Q^+^ macrophage. *CSF1*^+^POSTN^+^ fibroblasts were closer to C1Q^+^ macrophages than their *CSF1*^-^ counterparts (**Figure 5H**). Representative images illustrate the spatial detection of RNA transcripts as discrete puncta (**Figure 5I**). Together, these results suggest that *CSF1* expression by POSTN⁺ fibroblasts may contribute to the accumulation and maintenance of C1Q⁺ macrophages within these stromal niches.

TIMP1 (tissue inhibitor of metalloproteinases 1) was also identified as a candidate ligand mediating communication between POSTN⁺ fibroblasts and C1Q⁺ macrophages (**Figure 5A**). This interaction was further supported by LIANA network inference, which ranked the TIMP1/CD63 pair among the strongest predicted interactions (**Figure 5J**). Elevated TIMP1 expression has been associated with poor prognosis in multiple cancers, including glioblastoma^54^. TIMP1 can bind directly to CD63, triggering intracellular signaling promoting tumor progression, through pro-survival, proliferative and EMT programs^55^. Using multiplex immunofluorescence, we identified CD63-expressing macrophages (CD63⁺CD68⁺) localized within regions enriched in TIMP1 and POSTN (**Figure 5K**). Quantification of the spatial proximity between TIMP-1 and CD63 pixels revealed shorter distances in HR compared to LR tumors (**Figure 5L**). In contrast, the relative tissue area occupied by either TIMP-1 or CD63 did not differ significantly between risk groups (**Figure 5L**, down). These findings suggest that the spatial organization of the HR tumor microenvironment that may favor TIMP-1/CD63-mediated signaling.

Together, these results identify CSF-1 and TIMP1 as candidate mediators of POSTN⁺ fibroblast to macrophage communication and suggest that a spatially organized signaling may contribute to macrophage accumulation and functional modulation. Collectively, these findings identify an oncofetal macrophage-stromal axis amplified in HR neuroblastoma that may contribute to tumor progression.

### Neuroblastoma cells express developmental ligands potentially involved in stromal reprogramming

Given the embryonal origin of neuroblastoma, we hypothesized that the oncofetal reprogramming of fibroblasts might be driven by tumor cells that retain developmental programs. To address this question, we characterized tumor cell heterogeneity and investigated further the interaction of tumor cells and fibroblast. The inspection of multiplex immunofluorescence images of tumor cells (TH) and POSTN revealed an intercalated pattern of POSTN^+^ fibers inside the tumor in HR samples (**Figure 4C**, **3G** and **S9A**). In contrast, POSTN^+^ fibroblasts in fetal adrenal glands were predominantly localized around the adrenal gland and not touching the developing neuroendocrine (medullary) cells inside it. Furthermore, regarding neuroendocrine/tumor cells, multiplex imaging data enabled the characterization of three phenotypic states. In fetal adrenal glands, medullary cells displayed heterogeneous expression of TH, CD57 and IFNγ, indicating phenotypic diversity within the developing sympathoadrenal compartment (**Figure 6B**). The same pattern of marker heterogeneity was observed in tumor samples, which led us to the stratification of neuroendocrine tumor cells (all of them TH^low to high^) into CD57^low^, CD57^high^ and IFNγ⁺ populations using a consistent gating strategy (**Figure S7B**). CD57 is commonly used to stain neuroendocrine cells, and it is expressed on early sympathoadrenal progenitors in the fetal adrenal medulla^56^. This phenotypic stratification is consistent with the diversity of tumor cell states identified in the single-cell atlas, however, neither *B3GAT1* (encoding CD57) nor *IFNG* were detected at the transcriptomic level (**Figure S8A**). Together, these phenotypic similarities are consistent with the persistence of developmental neuroendocrine features in neuroblastoma.

**Figure 6.**
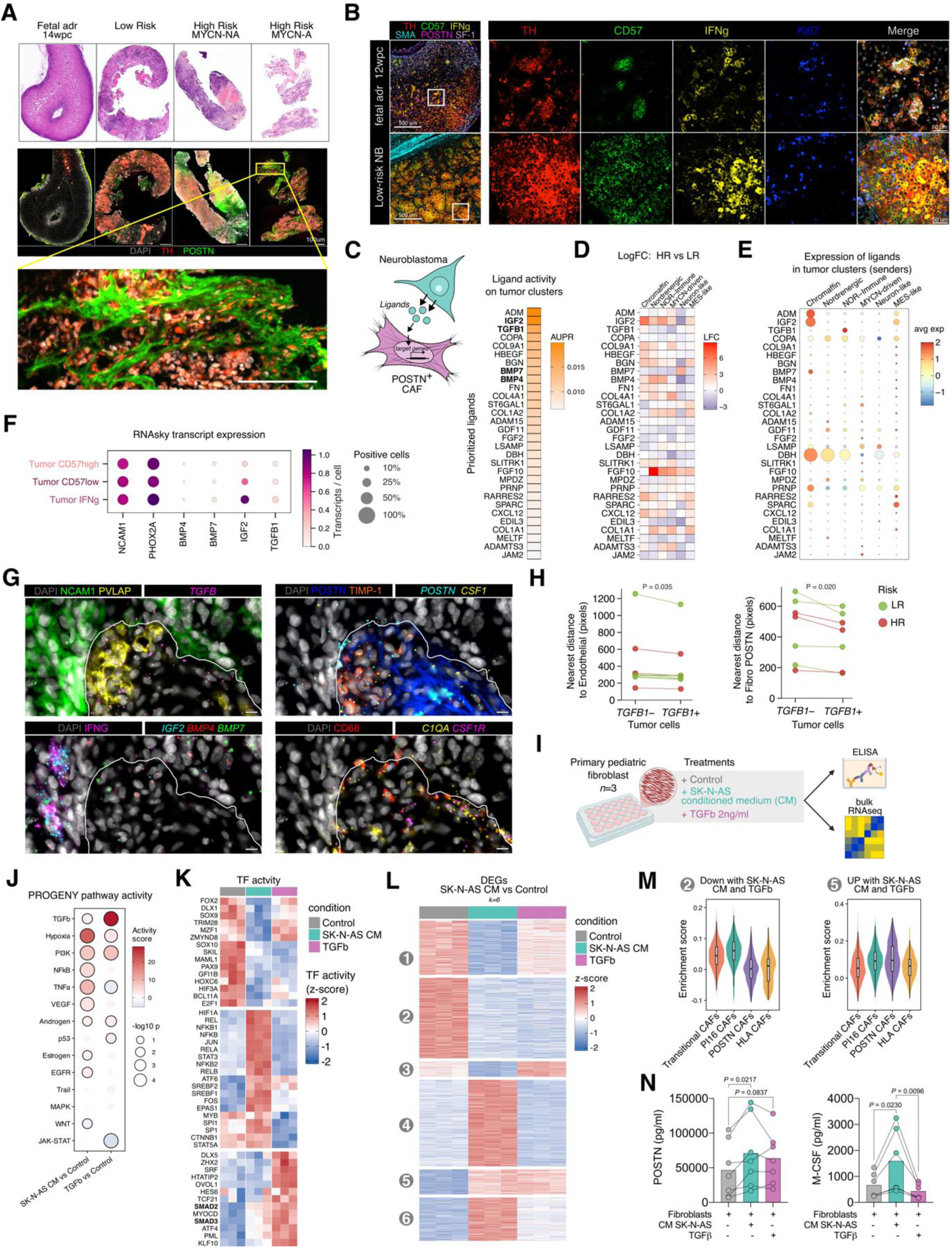
Tumor cells instruct fibroblasts into an oncofetal program. **(A)** Representative hematoxylin and eosin (H&E) staining (top) and multiplex immunofluorescence images (bottom) showing TH (tumor) and POSTN staining across conditions. Magnification of a HR MYCN-A sample. Scale bar = 100 µm. **(B)** Representative multiplex immunofluorescence images of fetal adrenal gland and LR neuroblastoma showing TH, CD57, IFNγ, and Ki67 expression. Scale bar = 50 µm. **(C-E)** NicheNet ligand activity analysis identifying tumor-derived ligands predicted to regulate gene expression in POSTN⁺ CAFs within the single-cell atlas. **(C)** Top-ranked prioritized ligands from tumor cells whose receptors are expressed on POSTN fibroblasts. **(D)** Differential expression (LFC, log fold change) of prioritized ligand between low- and high-risk samples (positive fold changeis more expressed on HR). **(J)** Dot plot show ing expression of top prioritized ligands across tumor cell states. **(F-H)** Multimodal spatial analysis combining protein and mRNA detection using RNAsky coupled to MACSima-based imaging. **(F)** Dot plot showing the expression of selected genes across protein-annotated tumor cells. Dot size represents the percentage of cells with detectable expression of each gene, and color intensity indicates the mean number of transcripts per cell. Both metrics were calculated per patient and subsequently averaged across patients to ensure equal contribution of each individual, irrespective of cell abundance. **(G)** Representative images of an HR neuroblastoma sample showing the spatial distribution of proteins and selected RNA transcripts (gene names in italics). The w hite outline delineates the tumor from the stromal region. Scale bars = 20 µm. **(H)** Distance from *TGFB1*-positive and *TGFB1*-negative tumor cells to the nearest-neighbor endothelial cell (left) or POSTN+ fibroblast (right). Each dot represents a patient, colored by risk. P values w ere calculated using a two-sided paired t-test. **(I-N)** Transcriptional and functional characterization of primary pediatric fibroblasts exposed to neuroblastoma-conditioned medium. **(I)** Experimental workflow. Primary pediatric fibroblasts were treated with SK-N-AS conditioned-medium (CM) or recombinant TGF-β followed by bulk RNA sequencing and ELISA analysis (*n*=3 independent donors). **(J)** Differential pathway activity inferred using PROGENy from SK-N-AS CM- or TGF-β-treated fibroblasts compared to controls. **(K)** Heatmap showing inferred transcription factor (TF) activity across control, SK-N-AS CM-treated, and TGF-β-treated fibroblasts. TFs w ere selected based on differential activity across treatment contrasts (FDR < 0.05). **(L)** Heatmap showing differentially expressed genes (DEGs) between SK-N-AS CM-treated and control fibroblasts (|log2FC| > 1, FDR < 0.05) across all nine fibroblast libraries, including TGF-β-treated samples. Expression values w ere variance-stabilized, corrected for donor effects, and z-scored per gene. Genes w ere grouped by unsupervised hierarchical clustering, w ith the dendrogram divided into six clusters. **(M)** Enrichment of gene signatures corresponding to clusters 2 and 5 (panel K) across fibroblast clusters identified in the single-cell atlas. **(N)** Quantification of Periostin (POSTN, left) and M-CSF (CSF-1, right) on supernatant of primary pediatric fibroblasts under control, SK-N-AS CM, and TGF-β treatment conditions, measured by ELISA (*n=* 3-4 donors in tw o independent experiments). Lines connect paired measurements from the same donor within each experiment. P values w ere calculated using two-sided paired student’s t-tests for the indicated comparisons.

To investigate whether tumor-derived signals promote the activation or maintenance of POSTN^+^ CAFs in NBL, we investigated potential signaling interactions between tumor cells and fibroblasts. It has been shown that developmental signals such as VEGFα, TGFβ and BMPs drive fetal-like reprogramming in the TME, reactivating embryonic programs in stromal and endothelial cells to support tumor progression^57–60^. To assess if this is the case in NBL, we used the single-cell atlas to infer ligand-receptor interactions between tumor cells (as senders) and fibroblasts (as receivers) using NicheNet analysis. Prioritized ligands included *TGFB1*, *BMP4/7*, *IGF2*, *FGF* (fibroblast growth factors) and ECM-associated ligands (**Figure 6C**), with predicted target genes consistent with fibroblast activation, extracellular matrix remodeling, and growth-factor responsiveness (**Figure S13A**). We analyzed the differential expression of the top ranked ligands between LR and HR samples on the neuroendocrine clusters (**Figure 6D** and **6E**). *IGF2*, a growth factor expressed almost exclusively during fetal development, was expressed by chromaffin and MES-like cells with increased expression on HR samples, while *TGFB1* was expressed by noradrenergic tumoral cells bearing immune-related genes and MES-like cells. Furthermore, *BMP4/7* were expressed by MYCN-driven and MES-like clusters. Finally, to validate the expression and spatial distribution of these candidate ligands at the single-cell level, we examined the RNAsky cohort, combining RNA detection with high-plex protein-based cell annotation (**Figure 5D**). Tumor cell identified by protein markers expressed *NCAM1* and *PHOX2A* (**Figure 6F**), supporting their cellular identity. Among the developmental ligands investigated, *BMP7* transcripts were enriched on tumor cells (**Figure S12B**), whereas *IGF2* showed prominent expression and was preferentially detected in IFNγ⁺ tumor cells (**Figure 6F** and **6G**). Although *TGFB1* transcripts were also detected in tumor cells, its expression was more abundant in endothelial populations (**Figure 6G** and **Figure S12B**), suggesting a shared source of TGF-β in NBL. Notably, *TGFB1*⁺ tumor cells were located significantly closer to endothelial cells and POSTN⁺ fibroblasts than their *TGFB1*⁻ counterparts (**Figure 6H**). Together, these findings support the presence of developmentally associated signaling programs in neuroblastoma and reveal a spatial organization in which *TGFB1*-expressing tumor cells preferentially localize near stromal and endothelial populations, suggesting a partial contribution of tumor-derived TGF-β signaling to fibroblast reprogramming.

### Neuroblastoma-derived factors induce POSTN^+^ CAF transcriptional program in primary fibroblasts

To experimentally investigate whether neuroblastoma-derived soluble factors could promote fibroblast activation and induce POSTN^+^ CAF-associated programs, we exposed primary pediatric fibroblasts to conditioned medium from the SK-N-AS neuroblastoma cell line and then performed bulk RNAseq analysis (**Figure 6I** and **Table S5**). TGF-β was used a positive control as it is known to induce oncofetal reprogramming and myofibroblast-like differentiation^57,60^. Principal component analysis (PCA) revealed distinct transcriptional profiles according to treatment condition (**Figure S13B**). Differential expression analysis revealed upregulation of inflammatory genes in fibroblasts exposed to SK-N-AS-conditioned medium (CM) compared with controls, such as *IL6*, *CXCL1/3/5/6/8* and *CCL8* (**Figure S13C** and **S13D**), accompanied by increased inferred activity of hypoxia, NF-κB and TNF-α signaling pathways (**Figure 6J**). Moreover, TGF-β pathway activity increased in both TGF-β and SK-N-AS CM treated fibroblast (**Figure 6J**), and SMAD2, a transcription factor downstream TGF-β, had an increased activity score in both conditions compared to control fibroblast (**Figure 6K and S13E**). These findings suggest that neuroblastoma-derived soluble factors activate TGF-β signaling in fibroblasts.

To identify transcriptional programs shared between SK-N-AS CM and TGF-β treatment, we performed unsupervised hierarchical clustering of differentially expressed genes according to their expression patterns across conditions (**Figure 6L**). Notably, clusters 2 and 5 comprised genes consistently downregulated or upregulated, respectively, following both treatments, suggesting a partial overlapping transcriptional response. We next assessed the enrichment of these gene signatures across CAFs populations identified in the single-cell atlas. Genes downregulated by both treatments (cluster 2) were preferentially enriched in PI16^+^ CAFs, whereas genes upregulated by both treatments (cluster 5) were enriched in POSTN^+^ CAFs (**Figure 6M**). On the other hand, genes upregulated only by SK-N-AS CM (cluster 4) were enriched in HLA^+^ CAF, consistent with an inflammatory profile (**Figure S13F**). Consistently, both SK-N-AS CM and TGF-β treatments increased POSTN secretion by fibroblasts, whereas increased M-CSF secretion was observed specifically following SK-N-AS-conditioned medium exposure (**Figure 6N** and **S13G**). Together, these findings indicate that neuroblastoma-derived soluble factors can promote fibroblast activation and induce transcriptional programs resembling those of POSTN⁺ CAFs, potentially contributing to the establishment of an oncofetal-like stromal microenvironment.

### Oncofetal fibroblast-macrophage axis predicts poor prognosis in MYCN-NA neuroblastoma

To assess the clinical relevance of relevant stromal and myeloid populations identified in our single-cell atlas, we deconvoluted cell-type proportions from the bulk RNA-seq neuroblastoma TARGET cohort^16^ using the single-cell atlas as reference (**Figure 7A**). This cohort comprises primary and relapse NBL tumors with annotated clinical and survival information. Cell-type deconvolution was performed using CIBERSORTx^61^, enabling estimation of the relative abundance of major tumor, stromal, and immune populations across patients (**Figure 7B** and **S14A**). Within the tumor compartment, estimated proportions of noradrenergic cells decreased with increasing clinical risk, whereas NOR-immune tumor cells were enriched in high-risk tumors lacking MYCN amplification. As expected, MYCN-driven tumor cells were selectively enriched in MYCN-A HR tumors. Among myeloid populations, HMOX1 ⁺ macrophages were reduced in LR tumors, while C1Q⁺ macrophages were preferentially enriched in HR MYCN-NA tumors, partially consistent with our previous findings on multiplexed imaging results (**Figure 3F**). Fibroblast populations were globally stable across risk groups. However, POSTN⁺ CAFs were significantly enriched in HR MYCN-A tumors, whereas HLA⁺ CAFs were increased in HR MYCN-NA NBL (**Figure 7B**). These results suggest that distinct fibroblast programs may be associated with different molecular high-risk contexts, highlighting the clinical relevance of studying macrophage-fibroblast interactions.

**Figure 7.**
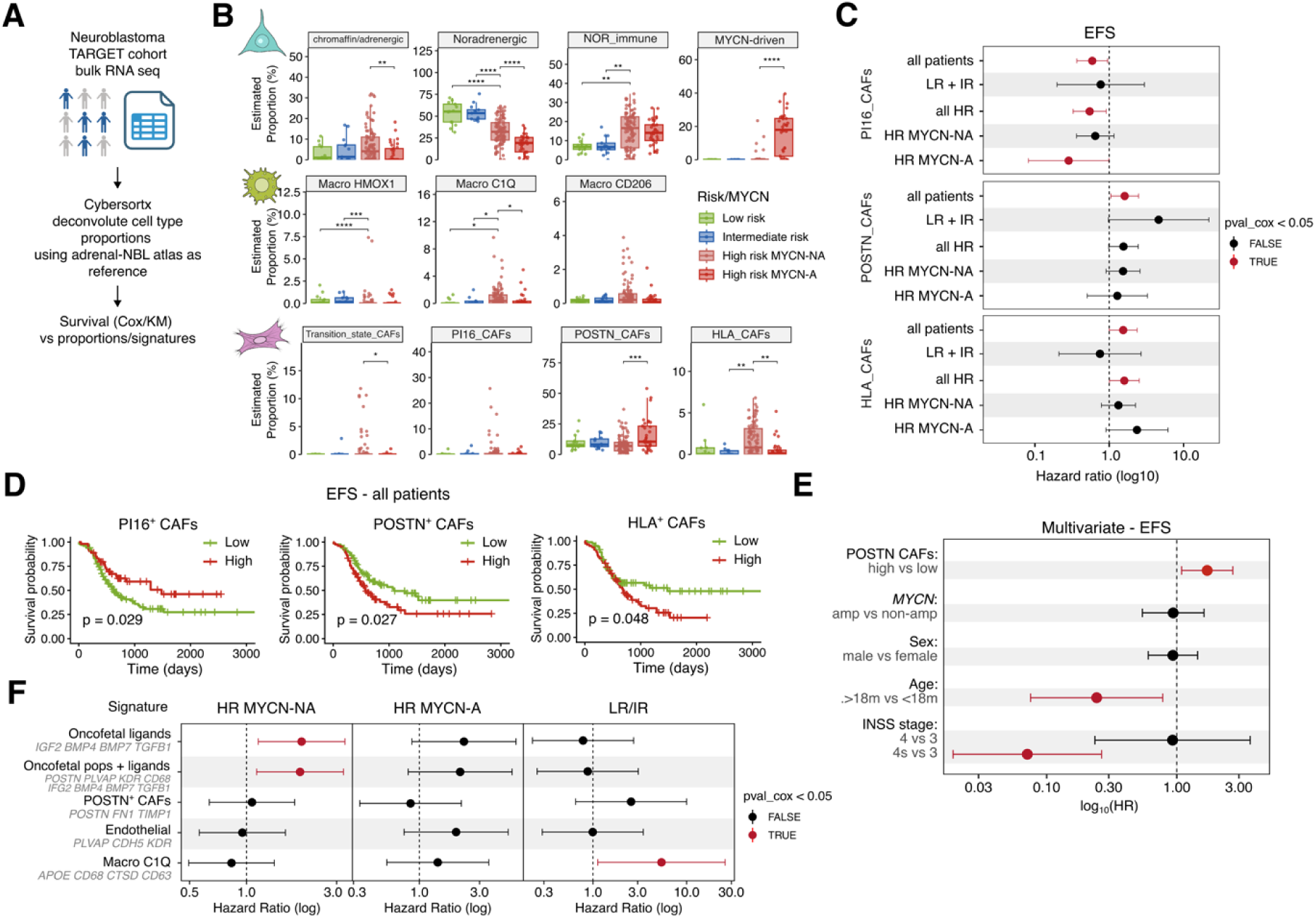
Analysis of independent bulk RNA-seq cohort validates POSTN⁺ fibroblasts as a clinically relevant population in NBL. **(A)** Target cohort analysis pipeline. **(B)** Estimated proportions of cell type of interest: tumor cells (top row ), macrophage populations (middle row ), and fibroblast populations (bottom row ). **(C)** Univariate cox proportional hazards analysis of fibroblast population abundance stratified by clinical risk groups. High/low groups defined by the median. **(D)** Kaplan-Meier curves for event-free survival (EFS) for significant variables from the Cox model (high versus low defined by median). **(E)** Multivariate Cox model including clinical data and POSTN⁺ fibroblast estimated proportions. **(F)** Univariate Cox proportional hazards analysis of oncofetal-related gene signatures stratified by clinical risk groups.

We next evaluated the association between estimated cell-type abundance and disease progression using univariate Cox proportional hazards models across tumor, macrophage and fibroblast populations (**Figure S14B** and **S14C**). Among these, the three CAF populations showed significant associations with event-free survival (EFS). We therefore focused on fibroblast subsets and stratified patients according to median abundance (high versus low) to calculate hazard ratios within clinically defined subgroups (hazard ratio > 1 associated with worse EFS) (**Figure 7C** and **Figure S14D**). HLA⁺ CAF abundance was associated with worse prognosis across the entire cohort, particularly within high-risk patients, independent of MYCN amplification. In contrast, higher PI16⁺ CAF abundance correlated with improved EFS both across all patients and within HR MYCN-A tumors. Notably, increased POSTN⁺ CAF abundance was consistently associated with inferior prognosis across the full cohort, with a trend toward higher hazard ratios in LR and HR MYCN-NA subgroups. Consistently, Kaplan-Meier survival analyses demonstrated that patients with high POSTN⁺ fibroblast abundance had significantly worse event-free survival compared to patients with low POSTN⁺ fibroblast proportions (**Figure 7D**). These findings indicate that POSTN⁺ fibroblast abundance may provide additional prognostic information beyond established genetic risk factors. To determine whether POSTN⁺ CAF abundance retained prognostic value independently of clinical variables, we performed multivariate Cox regression analysis including MYCN status, sex, age at diagnosis, and disease stage (non-correlated clinical variables shown in **Figure S14E**). Notably, high POSTN⁺ fibroblast abundance remained significantly associated with worse survival after adjustment for these covariates in all the cohort (**Figure 7E**) and also in MYCN-non-amplified patients (**Figure S14F**), supporting POSTN⁺ fibroblasts as an independent negative prognostic factor in NB, especially in MYCN-NA patients.

Because our earlier analyses identified an oncofetal reprogramming axis linking tumor and endothelial signals to POSTN⁺ fibroblasts, and fibroblast-derived cues to C1Q⁺ macrophage differentiation, we next evaluated the clinical impact of this composite oncofetal hub. We performed univariate Cox analyses using gene signatures representing key ligands and cellular components of the PLVAP-POSTN-C1Q axis (**Figure 7F**). Notably, oncofetal signatures (ligands and population + ligands) were significantly associated with worse prognosis in high-risk MYCN-NA patients, whereas no significant association was observed in the low-risk group. In contrast, individual cell-type signatures alone showed limited prognostic value, with the exception of the C1Q^+^ macrophage signature, which was associated with worse outcome in low-risk patients. Collectively, these findings validate POSTN⁺ fibroblasts as a clinically relevant stromal population and support a model in which oncofetal fibroblast-macrophage-endothelial programs contribute to aggressive disease biology in NBL.

## Discussion

In this study, we built a multi-scale framework of the neuroblastoma tumor microenvironment by integrating spatial transcriptomics, a large fetal-tumor single-cell atlas and multiplex imaging. This approach revealed that neuroblastoma-associated macrophages are not uniformly distributed but instead segregate into distinct anatomical niches, with resident-like CD206^+^ macrophages enriched in the adrenal cortex, fetal tissue and stromal compartment, and monocyte-derived-like macrophage states, including HMOX1^+^ and C1Q^+^ macrophages, localized to intratumoral and also stromal compartments. Our spatial analyses uncovered oncofetal domains enriched in high-risk NBL in which C1Q^+^ macrophages colocalize with POSTN^+^ fibroblasts and PLVAP^+^ endothelial cells. These populations displayed transcriptional and spatial features reminiscent of oncofetal niches previously described in adult malignancies^26,27^. Beyond their spatial organization, we identified candidate signaling pathways connecting tumor cells, fibroblasts and macrophages and demonstrated that neuroblastoma-derived soluble factors induce fibroblast transcriptional programs resembling those of POSTN⁺ CAFs. Finally, deconvolution of an independent cohort identified POSTN⁺ fibroblast abundance as a robust predictor of poor event-free survival, supporting the clinical relevance of the oncofetal program in aggressive disease. Collectively, our findings support a model in which tumor-driven stromal reprogramming and spatially organized fibroblast-macrophage interactions contribute to the establishment of a distinctive microenvironment in aggressive neuroblastoma.

A central finding of our work is the spatial and transcriptional heterogeneity of macrophages in neuroblastoma, consistent with the emerging view that TAMs comprise multiple ontogenies and activation trajectories shaped by local tissue context. While macrophage abundance has been associated with adverse outcome in neuroblastoma^8,18,30,62,63^ and other malignancies, our data emphasize the importance of which macrophage programs are present, and where they reside. The macrophage diversity, spanning inflammatory programs (CD206^+^), towards lipid-associated (HMOX1^+^) to stress-responsive states (C1Q⁺), parallels macrophage architectures reported in adult solid tumors ^20^. Those studies have broadly associated HMOX1^+^ macrophages, also expressing SPP1, CD9 and TREM2, with worse prognosis^20^. Although our single-cell atlas was in line with this, our spatial transcriptomic and proteomics results pointed to C1Q^+^ macrophages as the ones associated with worse disease. C1Q^+^ macrophages showed shared transcriptomic features with the other two macrophage subtypes, and likely correspond to long-lived monocyte-derived macrophages^64^. On the other hand, resident-like CD206⁺ macrophages aligned with fetal adrenal macrophage programs and were spatially positioned outside the tumor core, suggesting that embryonically-derived macrophage populations may contribute to adrenal homeostasis, however, their role on promoting tumor growth was not covered by this work. Our data refine prior single-cell descriptions of neuroblastoma TAM diversity by adding a spatial dimension, indicating that macrophage programs may be highly influenced by their location.

Our data also reveals that both neuroblastoma tumor cells and stroma display features of developmental programs persistence. Tumor samples contained multiple CAF programs, including PI16⁺ and transitional fibroblasts that may reflect precursor-like states, as well as a POSTN⁺ fibroblast population enriched for extracellular matrix remodeling and developmental programs. Even though they were not abundant on the single cell atlas, imaging data revealed that POSTN⁺ fibroblasts are dominant in the fetal adrenal gland and they reappear in high-risk tumors, supporting the concept that also embryonal cancers may co-opt developmental programs to establish permissive microenvironments. Oncofetal reprogramming has been described in adult malignancies ^25–27,65^, in which developmental signals such as TGF-β and BMP reshape stromal identity and function^57,60^. In neuroblastoma, our ligand-activity analyses similarly implicated tumor cues as candidate drivers of fetal-like POSTN⁺ CAF programs, suggesting that malignant neuroendocrine states may actively instruct stromal remodeling. Such reprogramming could influence multiple aspects of tumor biology, including matrix architecture, vascular specialization, and immune cell trafficking, making stromal programs a plausible key for both stratification and therapeutic intervention.

A key finding of this study is the identification of spatially restricted “oncofetal hubs” comprising POSTN ⁺ fibroblasts, C1Q⁺ macrophages, and PLVAP⁺ endothelial cells that expand in high-risk neuroblastoma. Similar multicellular hubs have been described previously, where POSTN⁺ extracellular-matrix CAFs and specialized endothelial programs coordinate macrophage recruitment and immune suppression^26,27^. Our data indicate that neuroblastoma harbors an analogous architecture, supported by transcriptomic and proteomic spatial analyses. Importantly, we identified potential candidate signaling mechanisms linking these compartments, including tumor-derived IGF2, BMP4, BMP7 and TGFβ. While these interaction networks require functional validation, their association with decreased event-free survival of an independent cohort argues that oncofetal signals as well as fibroblast-macrophage crosstalk is a common feature of high-risk NBL. The clinical relevance of this oncofetal program was especially significant on MYCN-non-amplified NBL samples, suggesting that stromal composition may refine risk stratification beyond tumor-intrinsic genetics.

Collectively, our study supports a model in which high-risk NBL is characterized by the emergence of a oncofetal stromal-vascular niche that drives monocyte-derived macrophage differentiation and potentially constrains productive antitumor immunity. By combining spatial transcriptomics with multi-sample atlas integration and protein-level validation, we provide a high-resolution cartography of neuroblastoma TME organization and identify POSTN⁺ fibroblasts as both a structural hub component and a clinically informative feature of high-risk disease. However, two limitations are notable. First, while computational inference and spatial colocalization enabled the hypothesizing of candidate pathways (including CSF1 and TIMP1-CD63), definitive causal relationships will require experimental validation. However, validation is limited by the scarcity of tumor samples and their small sizes. Second, our spatial cohort size is necessarily limited by tissue availability, and broader validation across additional independent spatial and/or transcriptomic cohorts is valuable to define the generality of these oncofetal hubs across anatomical sites and their persistence after therapy. Despite these limitations, our findings provide a mechanistic piece of work linking developmental programs to fibroblast reprogramming and macrophage organization in neuroblastoma and highlight oncofetal fibroblast-macrophage niches as candidates for improved patient stratification.

These findings extend the concept of oncofetal stromal organization to a pediatric embryonal malignancy and identify fibroblast-macrophage communication as a potential therapeutic vulnerability in high-risk neuroblastoma.

## Material and Methods

### Human tumor samples

Fresh tumor samples and formalin-fixed paraffin-embedded (FFPE) blocks were obtained at diagnosis from patients treated for neuroblastoma in the Department of Pediatric and Adolescent Oncology at Gustave Roussy. The present analyses were conducted according to the institutional protocol “Neuroblastoma-Immuno” (Principal Investigator: Claudia Pasqualini). Written informed consent for sample collection and subsequent analyses was obtained from patients and/or their legal guardians in accordance with institutional and regulatory requirements.

### Human fetal samples collection

Human fetal tissues were obtained with approval from the SingHealth Centralized Institutional Review Board, Singapore, and in accordance with institutional guidelines and the principles outlined by Polkinghorne (Review of the Guidance on the Research Use of Fetuses and Fetal Material - National Library of Medicine Institution, n.d.). Written informed consent for the use of fetal tissues for research was obtained from all participants prior to sample collection. Fetal adrenal glands were collected from elective terminations of pregnancy performed for psychosocial indications during the second trimester (12-22 weeks of estimated gestational age). Gestational age was determined by clinical assessment and ultrasound. All fetuses were assessed as structurally normal by prenatal ultrasound examination prior to termination and confirmed by gross morphological evaluation following the procedure.

### Pediatric skin biopsies collection

Primary dermal fibroblasts were generated from skin biopsies obtained from children treated for paediatric cancer within the framework of the multicentre Immune-Organoids study (Engineering Immune Organoids to Study Pediatric Cancer; NCT05890781), sponsored by Gustave Roussy. The study was conducted in accordance with the Declaration of Helsinki and approved by the appropriate French ethics committee (Comité de Protection des Personnes, CPP). Written informed consent for sample collection and use for research purposes was obtained from the parents or legal guardians of all participants. Skin biopsies were processed under sterile conditions, and fibroblasts were isolated and expanded in vitro prior to use in subsequent experiments

### Neuroblastoma-Adrenal gland single cell atlas

#### Data collection

Count matrixes of available datasets^8,31–34^ were downloaded from data repositories as GEO or sent by the corresponding author (Costal *et al*, 2022^30^). Based on the clinical metadata provided, only samples from primary tumors in the adrenal glands were included. Metadata was collected from the different publications and was compiled in the **Table S1**.

#### Risk classification

The risk group reported in each dataset was systematically reviewed based on age, stage and MYCN status, whenever available. In three discrepant cases, samples were reassigned to the high- or low-risk group based on these parameters.

#### Data integration

Quality control processing was performed for each dataset independently. We filtered out cells with less than 500 counts and more than 6000 or 7000 counts and with high mitochondrial genes (depending on the dataset), as well as genes expressed in less than 3 cells. Dataset from Costa *et al.,* was not filtered as the matrix was already filtered by the corresponding authors. Then count matrices from all datasets were merged and standard Seurat v4 pipeline was performed. Briefly, we performed normalization, identification of top 5000 variable genes for further analysis, scaled data regressing out mitochondrial genes and calculated PCAs with npcs = 30. To integrate by patient sample, we used Harmony through the IntegrateLayers() function of Seurat with max_iter = 30 and orig.reduction = “pca”. UMAP dimension reduction was performed with the RunUMAP() function with reduction = “harmony” and dims = 1:30. For clustering, FindNeighbors() and FindClusters() functions of the Seurat package were used with the first 50 significant PCs and a resolution of 0.2, respectively. DEGs per cluster were calculated using the FindMarkers function (with min.pct = 0.35, logfc.threshold = 0.25). For signature enrichment we used the function AddModuleScore().

#### Annotation of cell clusters

Major cell lineages were annotated by the enrichment of signatures of cell populations present in the adrenal gland (**Table S1**, shown in **Figure S1C**) and then confirmed with DEGs for each cluster (**Figure S1D**). Then each cell lineage was subsetted, re-integrated as describe above and re-clustered to finely annotate all cell populations. Re-integration was done filtering out patients with less than a total of 3 cells.

Neuroendocrine cells classified as Neuroblastoma and Neuroblastoma_prolif were selected for the neuroendocrine zoom. Harmony integration was performed with the same parameters as above, with the exception that we regressed out cell cycle genes. Seurat clustering was performed with a resolution of 0.1. Mesenchymal cells were re-integrated as described above. Seurat clustering was performed with a resolution of 0.8. Immune cells were re-integrated as described above and clustering was performed with a resolution of 0.3. To annotate immune cells we performed label transfer using MapQuery() function from Seurat, using their default reference pbmc_multimodal. Each immune cluster was annotated by the most abundant predicted cell type. Finally, myeloid cells were subsetted from the immune zoom, re-integrated as described above and clustered with a resolution of 0.15.

#### GO and Hallmark MsigDB gene set enrichment

Gene set enrichment analysis was performed using the EnrichR R package (v3.4). For each annotated cluster, we defined an input gene set as the DEGs with log2 fold change (avg_log2FC) > 1 from the differential expression results. Enrichment was computed against the following EnrichR libraries: GO Biological Process 2023, GO Molecular Function 2023, GO Cellular Component 2023, and MSigDB Hallmark 2020. Enrichment results were ranked using adjusted p-values provided by EnrichR. For visualization, the top 5-10 significantly enriched terms per cluster were selected based on the lowest adjusted p-values.

#### Copy number variation inference

Inference of CNVs was performed with inferCNVpy. All cell types except for medullary/tumor, fibroblast, and Schwann cells, were included as reference cells. Infercnvpy (v0.4.2) was used to infer copy number variations from the normalized counts (with window_size = 250 and step = 1). Cells were clustered according to CNV profiles and clusters with a CNV score higher than 0.008 were assigned as neoplastic cells.

### Merscope spatial transcriptomic

#### Merscope experiment

Formalin-fixed paraffin-embedded (FFPE) surgical tissue blocks and biopsies were sectioned at 5 µm-thick sections following the manufacturer’s guidelines (Vizgen protocol 91600112 RevB). Two sequential sections were cut for each region of interest (ROI), one placed on MERSCOPE slide and the other stained with H&E. Slides were dried for 1 hour at 55 °C, then at room temperature for 2 hours before storage at -20 °C. Deparaffinization and decrosslinking steps were performed as described in the MERSCOPE protocol (protocol 91600112 RevB). Cell boundary staining and RNA anchoring were carried out overnight. Gel embedding steps were performed according to the MERSCOPE protocol (protocol 91600112 RevB). To ensure optimal tissue clearing and digestion, sections were first incubated with Proteinase K (NEB P8107S; 1:10 dilution in Clearing Premix PN 20300114) for 5 hours, followed by a second incubation with a diluted Proteinase K solution (NEB P8107S; 1:40 dilution in Clearing Premix PN 20300114) for 19 hours at 47 °C in a humidified incubator. A 4-hour enzymatic digestion at 37 °C was then performed using 200 µL of Digestion Premix (Vizgen PN 20300005) supplemented with 5 µL of RNase inhibitor (NEB M0314L). Autofluorescence quenching (PN 10100003) was performed for 4 hours at room temperature. A custom MERSCOPE gene panel was used (see Table S4), and probes were hybridized for 48 hours at 37 °C. Slides were prepared for imaging according to the manufacturer’s instructions (protocol 91600001 RevF) and loaded onto the MERSCOPE instrument and analyzed.

#### Raw data processing

Raw MERSCOPE data were processed using SOPA (v1.1.5). Cell segmentation was performed with Baysor (v0.7.1). For each sample, cells with fewer than 15 transcript counts were excluded from downstream analyses. All subsequent analyses were conducted in Python (v3.10) using AnnData (v0.10.9) and Scanpy (v1.10.4).

#### Integration

To integrate the four samples and correct for batch effects, we used scVI (v1.3.0). A model was trained using the sample identifier as a batch covariate under settings; gene_likelihood=“nb”, max_epochs=50, early_stopping=True. The latent representation (n_latent = 30) was extracted and used for downstream dimensionality reduction and clustering. Nearest-neighbor graphs were computed using sc.pp.neighbors on the scVI latent space, followed by UMAP embedding (sc.tl.umap) and leiden clustering (sc.tl.leiden, resolution = 0.5-1.0 depending on lineage-specific analyses).

#### Annotation

Major cell types were annotated based on canonical marker gene expression and cross-referenced with the integrated single-cell RNA-seq atlas. For fine annotation, major lineages (tumor, stromal/endothelial, and immune) were subsetted, re-integrated as described above, and re-clustered to identify transcriptionally distinct subpopulations. Differentially expressed genes (DEGs) were identified using Scanpy’s sc.tl.rank_genes_groups (t-test) with Benjamini-Hochberg correction for multiple testing.

#### Spatial domain analysis

Spatial transcriptomic domains were defined using NOVAE (v1.0.3). Spatial neighbor relationships were computed using a radius=80, and a pretrained human NOVAE model was fine-tuned on the dataset to generate hierarchical domain assignments. Domains were annotated based on enrichment of structural cell types and pathway signatures. Hallmark pathway enrichment scores were computed using gene set scoring (sc.tl.score_genes) based on MSigDB Hallmark gene sets. Scores were averaged per domain and visualized by hierarchical clustering.

#### Spatial density correlation analysis

To quantify spatial co-localization patterns between annotated cell populations, we performed spatial density correlation analysis based on binned cell coordinates. For each slide, cell centroid coordinates were extracted and partitioned into a uniform two-dimensional grid (50×50 bins) spanning the full tissue section. For each annotated cell type, a two-dimensional histogram of cell counts per spatial bin was computed. Density maps were flattened into one-dimensional vectors and concatenated across slides to generate a global spatial density profile per cell type. Spatial bins containing no cells were excluded from the analysis to avoid artificial inflation of correlation estimates. Pairwise spatial correlations between cell-type density vectors were computed using Pearson correlation coefficients. Corresponding p-values were calculated using two-sided tests implemented in scipy.stats.pearsonr. Hierarchical clustering was performed on the correlation matrix using average linkage and Euclidean distance.

#### Correlation between atlas and spatial clusters

To assess transcriptional similarity between spatial transcriptomics (MERSCOPE) clusters and scRNA-seq atlas’s clusters, we performed correlation analysis between the two platforms. Expression data from both platforms were log-normalized and average gene expression was computed per cluster. Genes shared between platforms were retained for analysis (all clusters comparison). Gene-wise Z-score normalization was applied across clusters and pairwise Pearson correlation coefficients were computed on the normalized average expression profiles. Correlation matrices were visualized using hierarchical clustering to assess lineage correspondence.

### Flow cytometry of neuroblastoma samples

Tumor samples were cut in 1mm pieces, resuspended in 2 ml of digestion medium (RPMI supplemented with fetal bovine serum (FBS) 10%, collagenase IV 0.25 mg/ml and DNase I 0.1 mg/ml) and the processed with gentle MACS (Miltenyi) using protocols human tumor 1, human tumor 2 and human tumor 3, with 15 min incubations at 37°C and 120 rpm between each protocol. After the last gentle macs run, samples were then aspirated through a 18G needle ten times and strained through 70-μm filter. Cells were washed with phosphate-buffered saline (PBS) and then incubated with live-dead staining 1:5000 in PBS (NIR L/D from Cytek) 10 min at room temperature. Finally, cells were stained in FACS buffer (PBS supplemented with FBS 1% and 0,02 mM EDTA) with monoclonal antibodies specific to HLA-DQ BUV395 (clone Tu169, BD, cat# 742614), HLA-DP BUV395 (clone B7/21, BD, cat# 750866), CD54 BUV496 (clone HA58, BD, cat# 741152), CCR2 BUV563 (clone LS132.1D9, BD, cat# 749076), CD169 BUV661 (clone 7-239, BD, cat# 750363), CD11b BUV737 (clone M1/70, BD, cat# 612800), CD16 BUV805 (clone 3G8, BD, cat# 748850), CD1c BV421 (clone L161, BioLegend, cat# 331526), CD31 Pacific Blue (clone WM59, BioLegend, cat# 303113), CD9 BV480 (clone M-L13, BD, cat# 746356), CD14 BV570 (clone M5E2, BioLegend, cat# 301831), CD11c BV605 (clone 3.9, BioLegend), CD19 BV650 (clone HIB19, BioLegend, cat# 302238), CD20 BV650 (clone 2H7, BioLegend, cat# 302336), CD3 BV650 (clone UCHT1, BioLegend, cat# 300468), CD123 BV711 (clone 7G3, BD, cat# 740722), CD86 BV786 (clone 2331 (FUN-1), BD, cat# 740990), CD4 FITC (clone SK3, Thermo Fisher Scientific, cat# 11-0047-42), CD15 cFluor B548 (clone HI98, Cytek, SKU R7-20026), CD45 PerCP (clone 2D1, BioLegend, cat# 368506), CD206 PerCP-eFluor710 (clone 19,2, Thermo Fisher Scientific, cat# 46-2069-42), CD163 PE/Dazzle 594 (clone GHI/61, BD, cat# 562670), streptavidin PE-Cy5 (BD, cat# 612935), GD2 PE-Cy7 (clone 14G2a, BioLegend, cat# 357307), HLA-DR PE-Fire 810 (clone L243, BioLegend, cat# 900000155), FOLR2 APC (clone 94b/FOLR2, BioLegend, cat# 391706), CD274 APC/R700 (clone MIH1, BD, cat# 565188), CD88 APC/Fire 750 (clone S5/1, BioLegend, cat# 344316), CD8 APC-Fire 810 (clone SK1, BioLegend, cat# 344764), and CADM1 (clone 3E1, Clinisciences, cat# CM004-6). Stained samples were acquired on a Cytek Aurora machine.

### MACSima spatial profiling

Preparation of slides was done according to Miltenyi Biotec protocol for FFPE sections. Briefly, 3 μm FFPE sections of tumor or fetal adrenal glands samples, were cut and dried overnight at 40°C. Dewaxing was done on Xylene for 20 min. Then, rehydration was performed on sequential incubation on ethanol 100%, 95%, 80%, 70%, 50% and distilled water, 1 min per solution. Immediately after, antigen retrieval was performed with Tris-EDTA Buffer, pH 9.0 (cat# ab93684) 20 min at 98°C. Finally, DAPI staining was performed for 10 min just before acquiring the sample.

| **Antigen** | **Clone** | **Fluorochrome** | **Company** |
|---|---|---|---|
| Actin (Smooth Muscle) | REAL650 | FITC | Miltenyi |
| APOE | EP1373Y | AF647 | Abcam |
| Arginase-1 | REAL1137 | APC | Miltenyi |
| C1q | POLY | FITC | Abcam |
| CCR7 | EPR23192-57 | AF647 | Abcam |
| CD107a (LAMP-1) | REAL653 | APC | Miltenyi |
| CD11b | REA1321 | PE | Miltenyi |
| CD11c | EP1347Y | AF488 | Abcam |
| CD14 | REA1314 | PE | Miltenyi |
| CD15 | VIMC6 | FITC | Miltenyi |
| CD16 | REA1324 | PE | Miltenyi |
| CD163 | REA1309 | PE | Miltenyi |
| CD1c (BDCA-1) | REAL1005 | FITC | Miltenyi |
| CD20 Cytoplasmic | REA1087 | FITC | Miltenyi |
| CD206 | EPR22489-7 | AF647 | Abcam |
| CD209 | REAL690 | APC | Miltenyi |
| CD3 | REA1151 | APC | Miltenyi |
| CD31 | REA1312 | PE | Miltenyi |
| CD36 | EPR22509-40 | AF488 | abcam |
| CD38 | REAL719 | PE | Miltenyi |
| CD39 | EPR20627 | AF488 | Abcam |
| CD4 | REA1307 | PE | Miltenyi |
| CD5 | REAL760 | PE | Miltenyi |
| CD56 (NCAM1) | REAL1142 | FITC | Miltenyi |
| CD57 | REA769 | PE | Miltenyi |
| CD63 | EPR5702 | AF647 | Abcam |
| CD68 | REA1306 | PE | Miltenyi |
| CD69 | EPR21814 | AF647 | Abcam |
| CD73 (NT5E) | REAL1172 | FITC | Miltenyi |
| CD79a | REA1142 | PE | Miltenyi |
| CD88 (C5AR) | REA1213 | APC | Miltenyi |
| CD8a | REA1024 | APC | Miltenyi |
| CD9 | 1021007 | AF647 | Biotechne |
| Fibronectin | F1 | AF647 | abcam |
| FOLR2 | OTI4G6 | PE | Biotechne |
| Galectin-3 | M3/38 | APC | Miltenyi |
| GLUT1 | REAL763 | PE | Miltenyi |
| HLA-ABC | REAL597 | PE | Miltenyi |
| HLA-DR | REAL550 | FITC | Miltenyi |
| HMOX1 | EP1391Y | AF488 | Abcam |
| IFN-γ | REAL788 | PE | Miltenyi |
| IL1B | 43N3D8 | FITC | Biotechne |
| Ki-67 | REA183 | FITC | Miltenyi |
| LYVE-1 | REAL1161 | FITC | Miltenyi |
| Mast Cell Tryptase | REAL798 | APC | Miltenyi |
| Metallothionein | REA1139 | PE | Miltenyi |
| MX1 | EPR24485-19 | AF647 | Abcam |
| Periostin | EPR20806 | AF555 | abcam |
| Podoplanin | REA446 | PE | Miltenyi |
| S100A4 | REAL1572 | Vio B515 | Miltenyi |
| S100A9 (MRP14) | REAL1441 | PE | Miltenyi |
| S100B | REAL1328 | PE | Miltenyi |
| Slug | REA404 | PE | Miltenyi |
| TIMP1 | EPR18352 | AF488 | abcam |
| Tyrosine Hydroxylase | EP1532Y | AF488 | Abcam |
| β-Actin | REA1148 | FITC | Miltenyi |

### MACSima analysis

#### MACSima data processing and cell annotation

Multiplexed imaging data generated using MACSima platform were processed using SOPA^48^ (v2.2.0). Cell segmentation was performed using cellpose based on DAPI staining. Segmentation masks were exported and imported into MACSiQview (Miltenyi Biotec) for downstream phenotypic annotation. For cell annotation, aggregated intensity values per cell were arcsinh-transformed to stabilize variance across channels and then Z-score scaled per marker, and cell gates were manually annotated as in **Figure S7B** using MACSiQview. Gating thresholds were determined using internal negative and positive controls by visual inspection of all the markers, and were applied consistently across regions of interest (ROIs). After annotation, cell labels were exported from MACSiQview and transferred back to the SOPA-generated AnnData object for spatial analysis using Python (v3.10), AnnData (v0.10.9) and Scanpy (v1.10.4).

#### Definition of spatial niches

For niche-level analysis, annotated cell populations were grouped into major compartments (tumor, stromal, immune, endothelial and cortex) and spatial domains were manually delineated using the sopa.spatial.vectorize_niches() function implemented in SOPA. These polygons defined structural tumor regions and stromal compartments per ROI. Cell-type proportions were calculated within each spatial domain.

#### Nearest-neighbor and distance analysis

Spatial proximity between cell populations was quantified using Squidpy. Nearest-neighbor distances were computed between selected cell populations based on cell centroid coordinates. For each ROI, the mean nearest-neighbor distance between predefined cell-type pairs (e.g., POSTN⁺ fibroblasts and macrophage subsets) was calculated to account for intra-sample spatial dependency. Statistical comparisons between conditions were performed using patient-level aggregated metrics.

#### Spatial niche enrichment analysis (QUICHE)

To identify differentially enriched multicellular niches across clinical groups, we applied QUICHE^66^ (QUantitative InterCellular nicHe Enrichment). Spatial neighborhoods were defined using local adjacency graphs derived from cell centroid coordinates. For each neighborhood, cellular composition vectors were computed and compared across conditions. Log2 fold-change enrichment values were calculated to identify niches preferentially enriched in low-risk or high-risk samples. Statistical significance was assessed using spatial false discovery rate (FDR) correction, and niches with spatial FDR < 0.05 were considered significant.

#### RNAsky spatial profiling

Preparation of slides was performed according to the Miltenyi Biotec protocol for RNAsky RNA detection in FFPE sections, using RNase-free water for all buffer preparations. Briefly, 5 μm FFPE sections were cut and dried at 60°C for 2 h. Sections were dewaxed in xylene for 20 min and rehydrated by sequential incubation in 100%, 95%, 80%, 70% and 50% ethanol followed by distilled water. Antigen retrieval was performed in Tris-EDTA buffer, pH 9.0 (cat# ab93684), for 20 min at 98°C. RNAsky probes were hybridized overnight at 45°C, followed by post-hybridization washes, overnight ligation at 37°C, amplification primer hybridization and overnight amplification at 30°C. Samples were subsequently fixed for 1 h at room temperature. DAPI staining was performed for 10 min immediately before acquisition. Multiplexed RNA and protein imaging detection were performed on the MACSima platform according to the manufacturer’s instructions.

### RNAsky analysis

#### Data processing and cell annotation

Protein imaging data were processed as described above for MACSima analysis. Cell segmentation was performed using Cellpose based on DAPI staining, and segmentation masks were imported into MACSiQview for manual cell annotation based on protein-marker expression. Cell-type labels were subsequently transferred to the corresponding SOPA-generated AnnData objects.

#### RNA transcript processing and quantification

Individual RNA transcript detection was done in MACSiQview with default settings and then exported together with their spatial coordinates and gene identity. Detected transcript were filtered using gene-specific Laplacian cutoffs to remove low-confidence signals. The filtered transcript coordinates were incorporated into the corresponding SpatialData files as spatial point features and aggregated to the Cellpose segmentation boundaries, generating per-cell transcript counts that were stored in the corresponding AnnData objects.

Transcript expression was analyzed according to the protein-based manual cell annotations. For each gene and cell population, expression was quantified as the mean number of transcripts per cell and the percentage of cells with detectable expression. For comparisons between clinical groups, values were first calculated at the individual-patient level and subsequently averaged across patients, ensuring that each patient contributed equally to group-level estimates.

#### Spatial proximity analysis of TIMP-1 and CD63

Spatial proximity between TIMP-1 and CD63 protein signals was quantified directly from multiplex immunofluorescence images using Fiji (ImageJ), independently of cell segmentation. Background fluorescence was subtracted from the individual TIMP-1 and CD63 channels using a rolling-ball algorithm with a radius of 50 pixels. Binary masks were generated by manual intensity thresholding to distinguish specific staining from background, followed by morphological closing. To restrict the analysis to tissue-containing regions, a tissue mask was generated from the DAPI channel by Gaussian smoothing (σ = 30 pixels), intensity thresholding, morphological closing and hole filling. TIMP-1- and CD63-positive binary masks were intersected with the tissue mask to exclude signals outside the tissue area. To quantify spatial proximity, a Euclidean distance transform was applied to the inverted TIMP-1 binary mask, assigning each pixel its distance to the nearest TIMP-1-positive pixel. Distances were subsequently extracted at CD63-positive pixels within the tissue mask, and the median distance was calculated for each region of interest (ROI) and converted to micrometers according to the image pixel size (1 pixel = 0.17 um). The relative abundance of TIMP-1 and CD63 staining was independently quantified as the percentage of tissue area occupied by each marker. For patients represented by multiple ROIs, measurements were averaged across ROIs to obtain a single value per patient.

### Cell line culture

SK-N-AS conditioned-medium from SK-N-AS cells was produced by plating 0.5×10^6^ cells in T25 tissue culture flaks. Cells grew for 4 days in complete medium supplemented with 10% heat-inactivated fetal bovine serum (FBS). At day 4, medium was replaced for complete DMEM supplemented with 0.5% FBS. Medium was collected after 4 days and centrifuged at 1000g for 10 min to remove cell debris.

### Primary fibroblast cell culture

Fibroblast were cultured on DMEM GlutaMAX™ (Gibco, cat number 10566016) supplemented with penicillin-ptreptomycin (Gibco, Cat#15070063), non-essential amino acids (Gibco, Cat #11140050), sodium pyruvate (Gibco, Cat# 11360070) and 10% FBS. For CM-treated fibroblast experiments, fibroblasts were plated at 30.000 cells per well in 48-well-plate in complete medium for 4 days. At day 4, the medium was replaced by 0.5% FBS for a starving phase of 4 days. On day 8, fibroblasts were treated with SK-N-AS conditioned-medium or TGFb 2ng/ml (PeproTech, cat# 100-21-10UG). After 3 days, fibroblasts were lysed for RNA isolation and supernatants were collected, centrifuged at 1000g for 10 min and frozen for subsequent ELISA measurement.

### ELISA quantification of POSTN and CSF1/M-CSF

Culture supernatants from treated fibroblasts were collected and centrifuged at 1000g for 10 min to remove cellular debris. Periostin (POSTN) and macrophage colony-stimulating factor (M-CSF) concentrations were measured using the Human Periostin SimpleStep ELISA Kit (Abcam, cat# ab326736) and the Human M-CSF SimpleStep ELISA Kit (Abcam, cat# ab327294), respectively, according to the manufacturer’s instructions. Briefly, samples and recombinant protein standards (in duplicate) were incubated with capture and detection antibodies for 30 min at room temperature. Following three washing steps, chemiluminescent HRP substrate was added, and luminescence was measured using a Tecan microplate reader. Protein concentrations were determined by linear interpolation from the corresponding standard curves of the mean values, followed by correction for sample dilution.

### Bulk RNA-seq of fibroblasts

Total RNA was extracted from treated fibroblasts with the QIAGEN RNeasy Micro Kit (cat# 74004). RNA concentration and integrity were assessed on an Agilent 2100 Bioanalyzer; eight of the nine libraries had RIN ≥ 8.8, and one Control sample with a lower RIN (4.1) was retained after confirming that it behaved as its condition in principal component analysis and sample-to-sample correlation. Strand-specific poly(A) mRNA libraries were prepared and sequenced at BGI Tech Solutions (Warsaw, Poland) on a DNBSEQ platform in paired-end mode (PE150), yielding a minimum of 20 million quality read pairs per sample. Quality control and read filtering were performed by the sequencing provider.

#### RNA-seq data processing, differential expression and gene clustering

Reads were pseudoaligned and quantified against the human reference transcriptome (GRCh38, Ensembl release 108) with kallisto (v0.50.1). Transcript abundances were summarised to gene level with tximport (v1.36.1), generating length-scaled TPM counts to account for differences in transcript usage between samples. Genes with fewer than 20 counts across all libraries were discarded. Differential expression was computed with DESeq2 (v1.48.2) on the nine fibroblast libraries (3 donors × 3 conditions) including donor as a covariate (∼ donor + condition), and log2 fold change (log2FC) estimates of the three pairwise contrasts (Control versus SK-N-AS CM, Control versus TGF-β, and TGF-β versus SK-N-AS CM) were shrunk with apeglm (v1.30.0). Differentially expressed genes (DEGs) were defined as absolute log2FC > 1 and FDR < 0.05. For PCA and heatmaps, variance-stabilising-transformed counts were used as the expression matrix, with donor effects removed using removeBatchEffect (limma, v3.64.3); non-coding and uncharacterised gene classes were filtered out before display and downstream analyses. DEGs between Control and SK-N-AS CM were displayed on a heatmap containing the Control, SK-N-AS CM and TGF-β libraries. Expression values were donor-corrected and z-scored per gene across all nine libraries together, and this matrix was used to group genes by unsupervised hierarchical clustering (Euclidean distance, Ward.D2 linkage), with the resulting dendrogram cut into six clusters (ComplexHeatmap v2.24.1). TGF-β-treated samples therefore contribute to the clustering as an unsupervised read-out of the CM-responsive programme, without being used to select the genes.

#### Pathway activity inference (PROGENy)

Pathway activity was inferred with decoupleR (v2.14.0) using the PROGENy consensus model of 14 canonical signalling pathways, with each pathway represented by the 500 genes most responsive to its perturbation. Activities were estimated with a multivariate linear model (run_mlm, minsize = 5) applied to the per-gene DESeq2 Wald statistic of the Control versus SK-N-AS CM and Control versus TGF-β contrasts. Pathways with P < 0.05 were considered significantly modulated.

#### Transcription-factor activity inference

Per-sample TF activity was estimated with decoupleR (v2.14.0) using a univariate linear model (run_ulm, minsize = 5) over the CollecTRI regulon collection, retrieved through OmniPath (OmnipathR v3.19.12), applied to the donor-corrected, z-scored expression matrix of the nine fibroblast libraries. Differential TF activity was computed by running the same model on the per-gene Wald statistics of six contrasts: the three pairwise comparisons between conditions, and each condition against the other two. P values were corrected within each contrast with the Benjamini-Hochberg procedure. For display, the ten most significant TFs in each direction were taken from every contrast (FDR < 0.05). Per-sample activity scores of the selected TFs were grouped by unsupervised hierarchical clustering (Euclidean distance, Ward.D2 linkage) and cut into three clusters. Activity scores, nominal P values and FDR for all TFs are provided in Table S5. SMAD2 and SMAD3 per-sample activity was displayed as the mean score per condition with individual donors overlaid, and conditions were compared pairwise with a two-tailed paired t test (paired by donor).

### Projection of the fibroblast response onto the neuroblastoma single-cell atlas

The stromal compartment of the single-cell atlas was subset and scored per cell with Seurat::AddModuleScore (Seurat v5.5.0) on log-normalised data, using the six gene clusters defined above as gene sets. Scoring was performed after subsetting to the stromal compartment, so that the control-gene background of AddModuleScore is calibrated on the same compartment in which the comparison is made. Genes absent from the single-cell matrix were dropped and gene coverage per set was recorded (Table S5).

### TARGET cohort analysis

#### Alignment

TARGET cohort samples were retrieved from NIH DbGAP platform after data access approval. Raw RNA fastq files from paired-end sequencing samples only were quality-controlled and processed using standard pipelines, including FastQC and fastp for quality assessment, adapter trimming, and filtering. Reads were aligned to the hg38 reference genome using STAR, and alignment quality was assessed with Qualimap. Gene-level counts were generated using featureCounts.

#### CIBERSORTx deconvolution

CIBERSORTx was used to deconvolve bulk RNA-seq profiles into resolved cell populations. As a single-cell reference, we used a raw count expression matrix derived exclusively from cell populations annotated in tumor samples (fetal samples excluded). Due to computational limitations, a subset of 35% of the total matrix (comprising 83.524 final cells) was used, ensuring all cell populations were appropriately represented. Deconvolution was performed using CIBERSORTx Fractions module (Docker implementation) with default parameters in single-cell mode (--single_cell TRUE). After deconvolution, we analyzed only clusters that were abundant and logically present in tumor samples.

#### Survival analysis

Clinical data including overall survival (OS) and event-free survival (EFS) were obtained from the TARGET cohort^16^. Survival times were analyzed in days. CIBERSORTx-estimated cell proportions were categorized according to the median estimated proportion across the cohort (> median, “high”; <median, “low”). Univariate Cox proportional hazards regression models were used to establish associations between cell population abundance and patient survival. Hazard ratios (HR) with 95% confidence intervals were derived from the model coefficients, and statistical significance for Cox models was assessed using Wald tests. Kaplan-Meier curves were generated for visualization of significant populations of interest, and statistical significance was evaluated using log-rank tests.

For multivariate analyses, Cox models were fitted on selected cell populations together with relevant clinical covariates, including age (binarized at 18 months), sex, INSS stage, and risk group where appropriate. Selection of variables was guided by previous significance in univariate analysis and biological relevance. To evaluate potential multicollinearity among predictors, pairwise association analyses and variance inflation factors (VIF) were calculated prior to multivariable modeling. All predictors retained in multivariable models had VIF values < 5. Finally, gene signature projection was performed directly on bulk RNA-seq data using single-sample gene set enrichment analysis (ssGSEA). Signatures of interest were used as gene sets and applied to logCPM-transformed bulk expression matrices to generate normalized enrichment scores. Patients were stratified according to median signature cutoff, and survival analyses were performed as previously described. Unadjusted two-sided p-values < 0.05 were highlighted as significant. All analyses were performed in R using the survival, survminer, and GSVA packages.

### Use of generative AI and AI-assisted technologies

During manuscript preparation, ChatGPT was used to improve language clarity and readability. ChatGPT and Claude were also used to assist with the development, refinement and debugging of computational analysis scripts. All AI-assisted code and resulting analyses were reviewed and validated by the authors. The authors take full responsibility for the accuracy and integrity of the analyses, scientific interpretations and final manuscript.

## Code availability

The neuroblastoma and adrenal gland single-cell atlas is available at https://macroverse.gustaveroussy.fr/nbl/. Code notebooks will be available on github. Any additional information required is available from the lead contacts.

## Acknowledgement

We would like to express our sincere gratitude to the Fondation Gustave Roussy for its generous support, and to the campaign “Guérir le Cancer de l’Enfant au 21e siècle” for its commitment to advancing research and improving outcomes for children with cancer. We thank the Experimental and Translational Pathology Platform, AMMICa, INSERM US23/UAR365 from Gustave Roussy, specially to Karine Godefroy, Nicolas Signolle and Abdelhafidh Belakermi. We are grateful to Dr. Isabelle Janoueix-Lerosey for sharing a dataset included in the single cell atlas and for fruitful scientific discussion. This work was supported by Fondation pour la Recherche Médicale (FRM: SPF202209015754) to J.V., and by the Fondation ARC pour la recherche sur le cancer (ARCPOST-DOC2022070005398) to C.d.l.C.

## Supplementary Figures

**Figure Supplementary 1.**
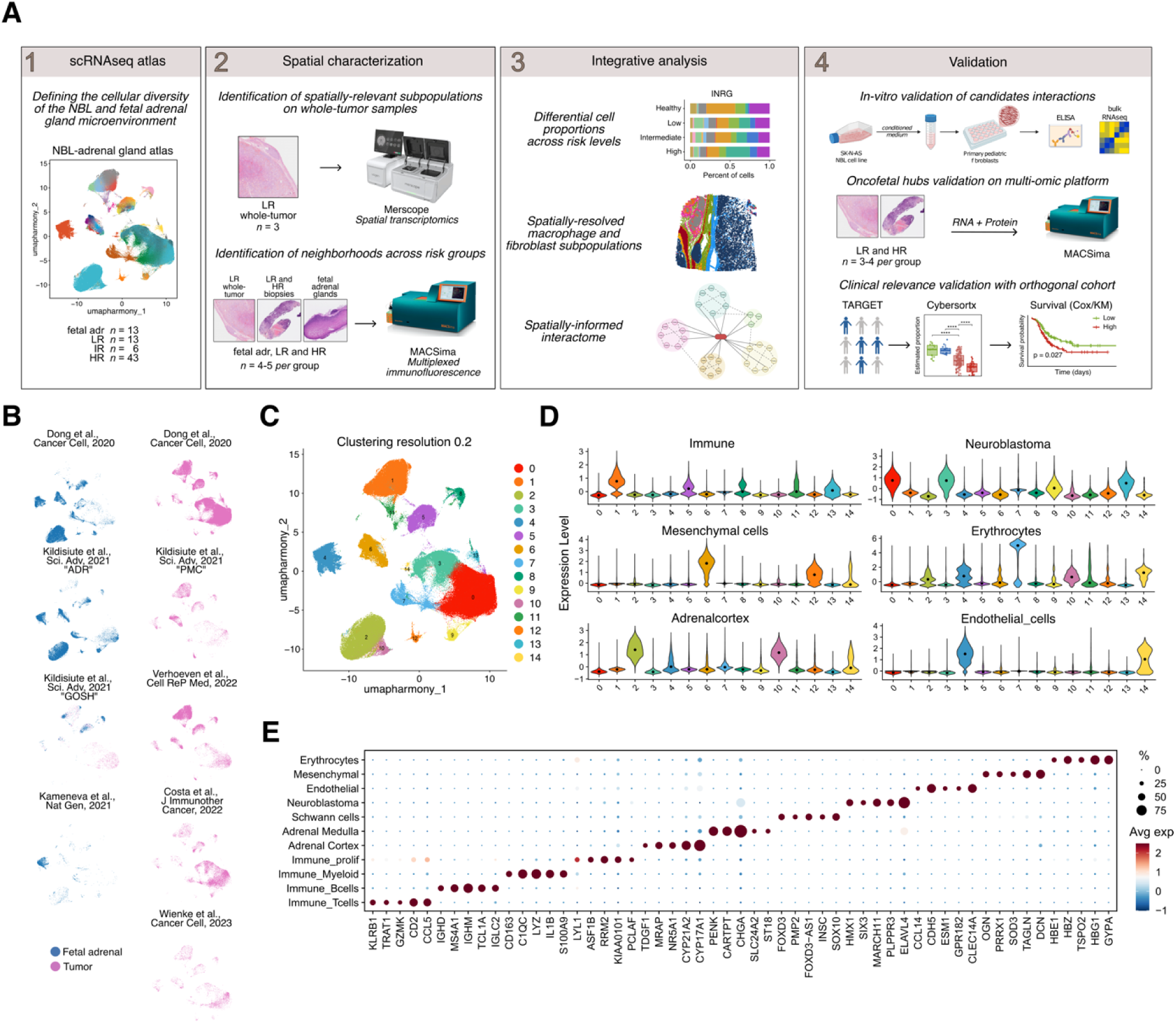
Single cell integration of fetal and neuroblastoma adrenal glands. **(A)** Current manuscript strategy to deconvolve macrophage-fibroblast interactions involved on immunosuppressive neuroblastoma development. **(B-D)** Integration of all cells from 9 dataset. **(B)** Full atlas split by dataset of origin. Tumor samples are in blue, while fetal samples in rose **(C)** UMAP showing clustering at resolution 0.2. **(C)** Signature scores per cluster. **(D)** Dot plot of top 5 DEGs per annotated cluster.

**Figure Supplementary 2.**
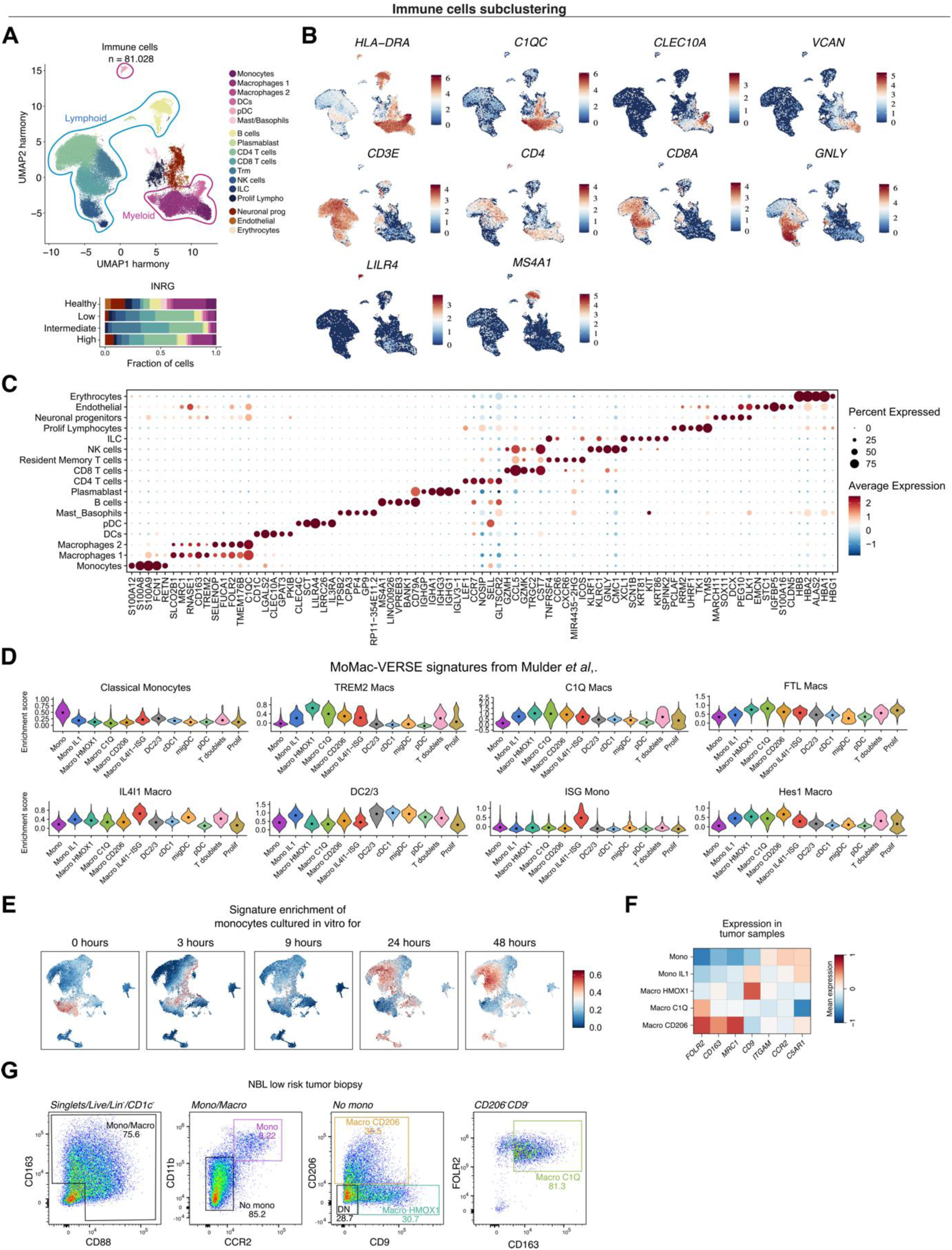
Immune cells and macrophage annotation details in fetal-NBL single cell atlas. **(A-C)** Annotation of myeloid cells in the single cell atlas. **(A)** UMAP of integrated immune cells. Proportion of each cluster across risk and tissue is shown. **(B)** Feature plots of immune cells for selected DEGs. **(C)** Top 5 DEGs per cluster. **(D)** Myeloid cells annotation. Enrichment of macrophage signatures per cluster. Signatures were obtained from Mulder *et al*.^20^. **(E)** Enrichment of signatures from monocytes cultured *in vitro* at different time points. **(F)** Tumor gene expression of surface markers per macrophage cluster. **(G)** Flow cytometry analysis of a low-risk NBL biopsy.

**Figure Supplementary 3.**
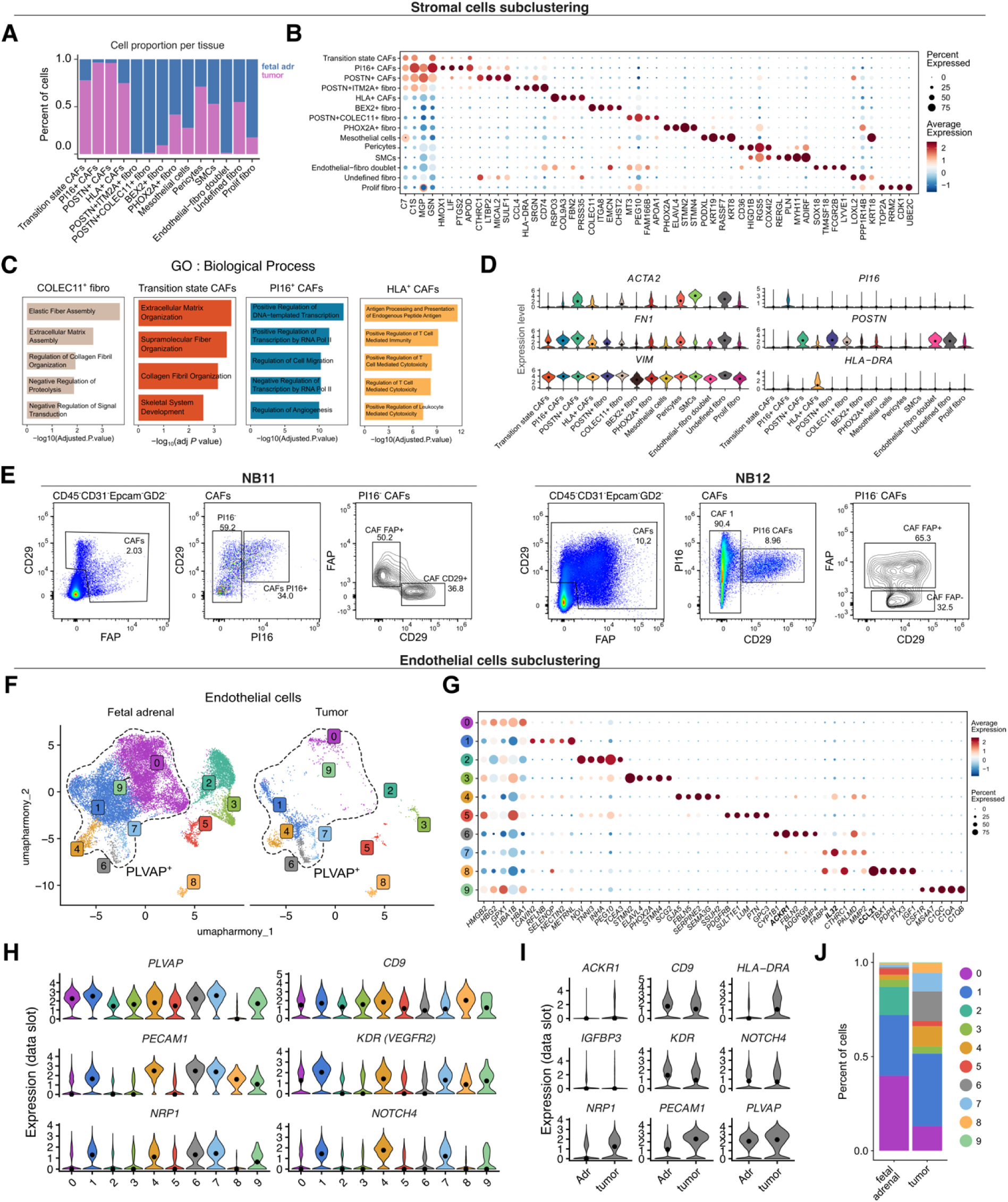
Stromal and endothelial cells annotation in fetal-NBL single cell atlas. **(A-E)** Annotation of stromal cells in the single cell atlas. **(A)** Proportion of fetal vs tumor cells per cluster. **(B)** Top 4 DEGs per cluster. **(C)** GO Biological process enriched in DEGs of fibroblast clusters. **(D)** Expression of key stromal markers per cluster. Dot represents the median. **(E)** Flow gating from two independent NBL biopsies from low risk patients. **(F-J)** Endothelial cells in the single cell atlas. **(F)** Endothelial UMAP embedding split by tissue. **(G)** Top 5 DEGs per cluster. **(H)** Expression of relevant markers per cluster. Dot represents the median. **(I)** Expression of relevant markers per tissue. Dot represents the median. **(J)** Clusters proportions per tissue.

**Figure Supplementary 4.**
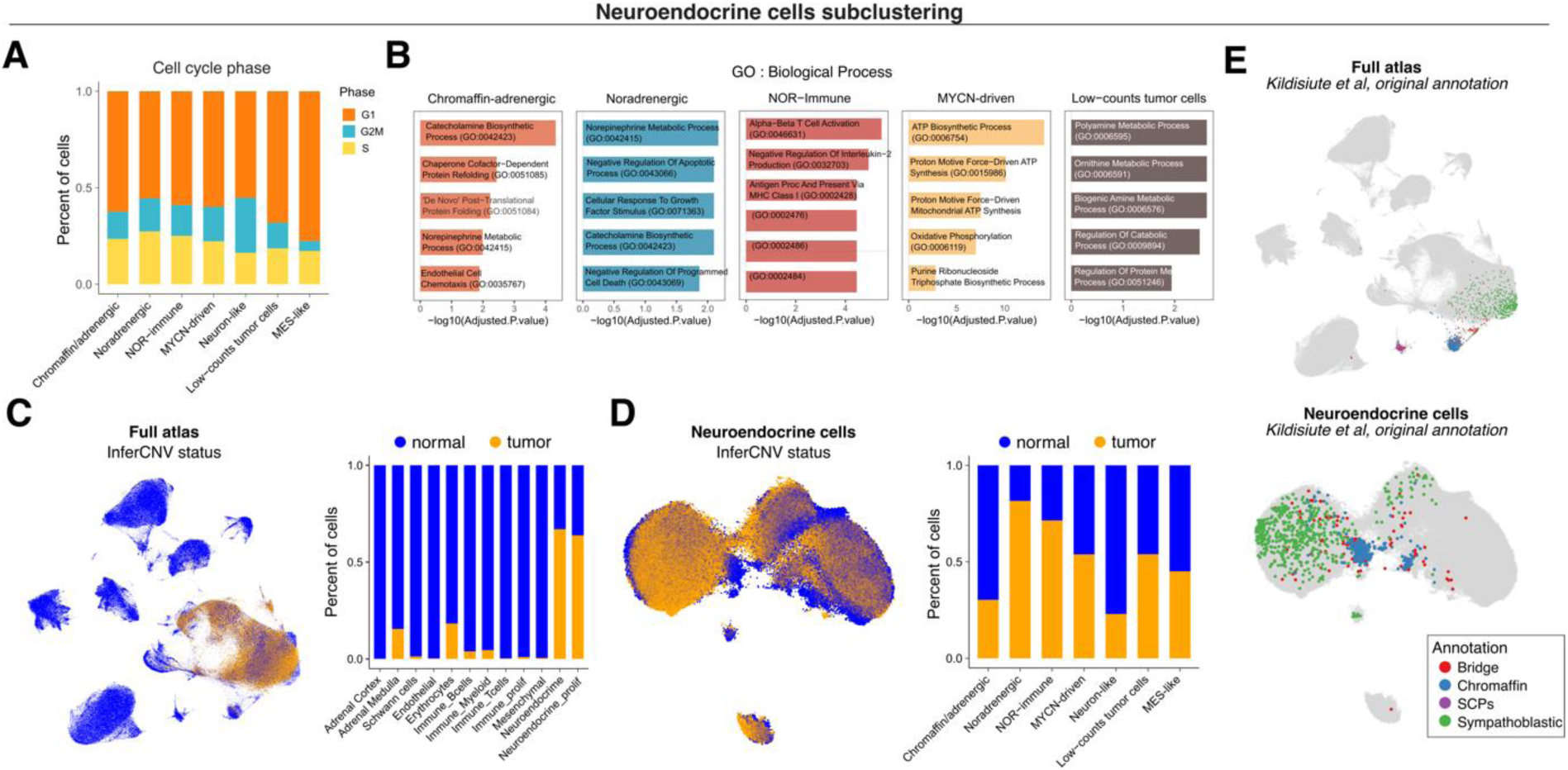
Tumor cell annotation details in fetal-NBL single cell atlas. **(A)** Percentage of cycling cells (in phase G2/M or S) per neuroendocrine cluster. **(B)** Enrichment of Gene Ontology Biological Process in DEGs of each cluster. **(C-D)** InferCNV analysis to define neoplastic cells. UMAP embedding and proportions per cluster, of the full atlas (C) and the subset of neuroendocrine cells (D). **(E)** Annotation of cells from Kildisiute *et al*.^33^, in the full atlas (up) and only neuroendocrine cells (down).

**Figure Supplementary 5.**
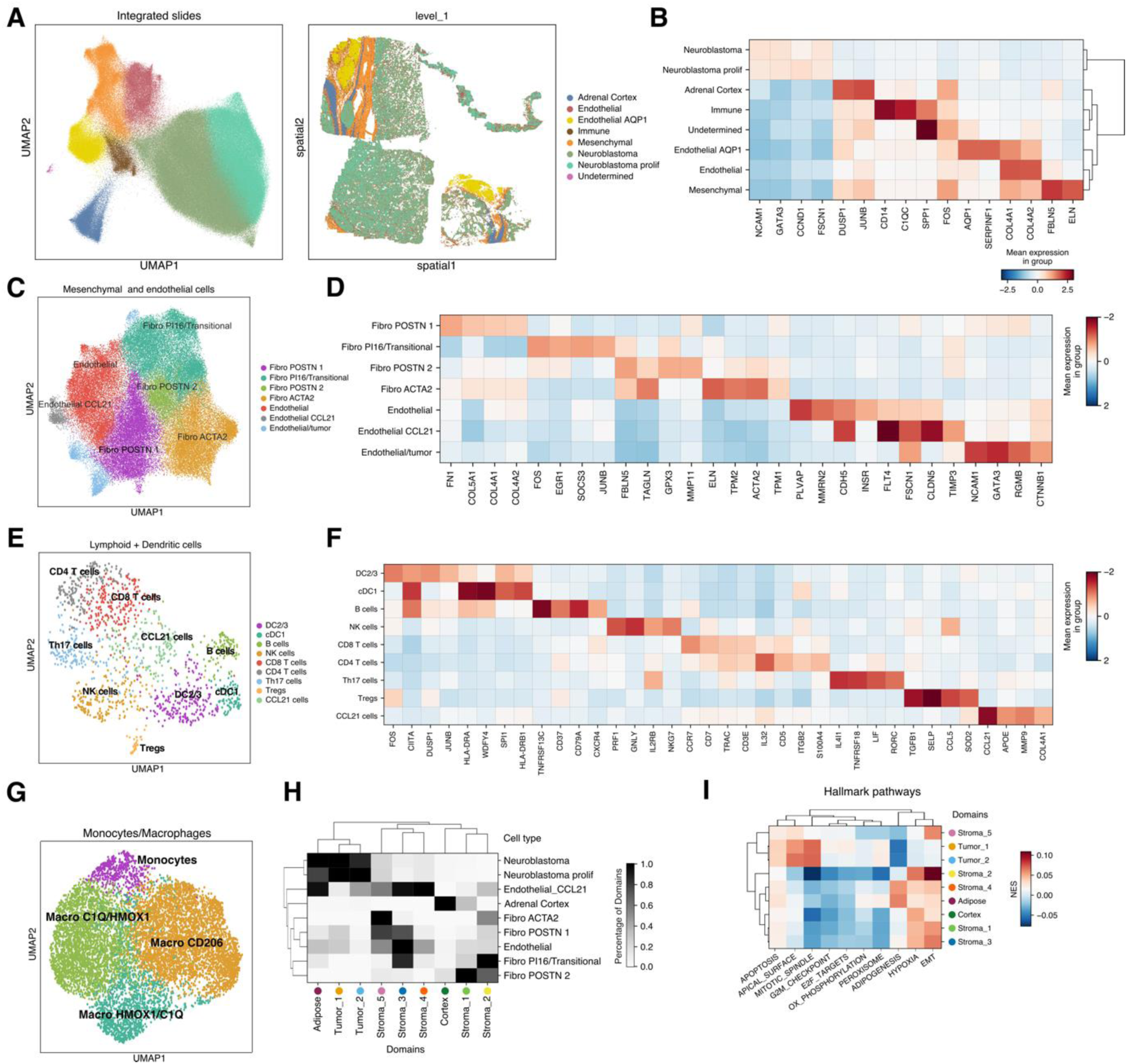
Annotation of cell populations in spatial transcriptomic dataset. **(A)** Left, UMAP of integrated neuroblastoma samples (*n*=4). Right, spatial distribution of major cell types. **(B)** Top 2 DEGs per major cell type **(C-D)** Annotation of mesenchymal and endothelial cells. UMAP **(C)** and top 4 DEGs **(D)**. **(E-F)** Annotation of lymphoid and dendritic cells. UMAP **(E)** and top 4 DEGs **(F)**. **(G)** UMAP of Monocytes/Macrophages. **(H)** Enrichment of structural cell types per domain. **(I)** Hierarchical clustering of hallmark gene sets scores per transcriptomic niche.

**Figure Supplementary 6.**
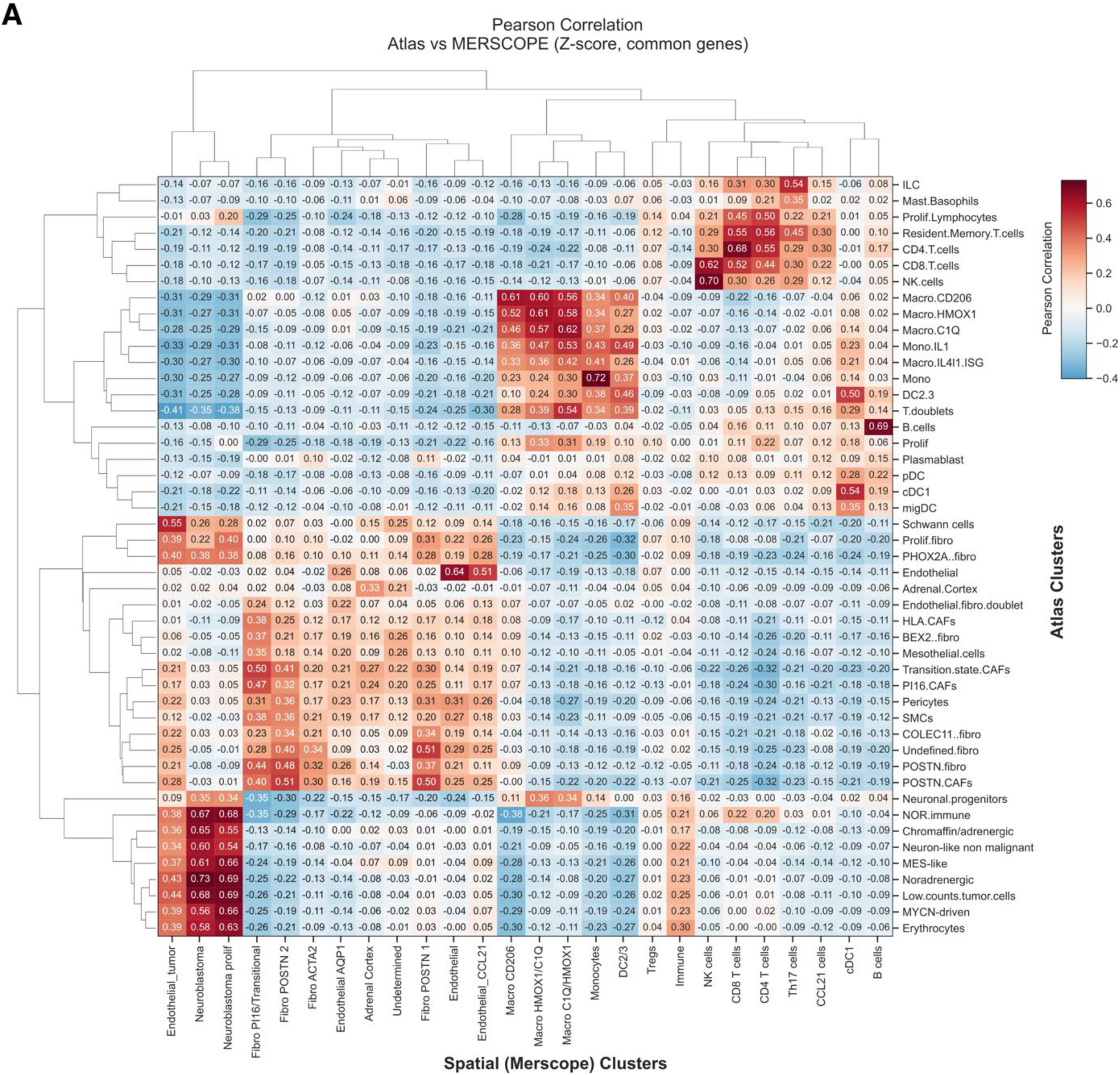
Correlation between MERSCOPE spatial transcriptomic and single cell RNA-seq atlas clusters. **(A)** Pairwise Pearson correlation coefficients between atlas and MERSCOPE clusters using the top 80 differentially expressed marker genes identified between the MERSCOPE clusters. Similarity matrix is visualized as a diverging heatmap centered at zero.

**Figure Supplementary 7.**
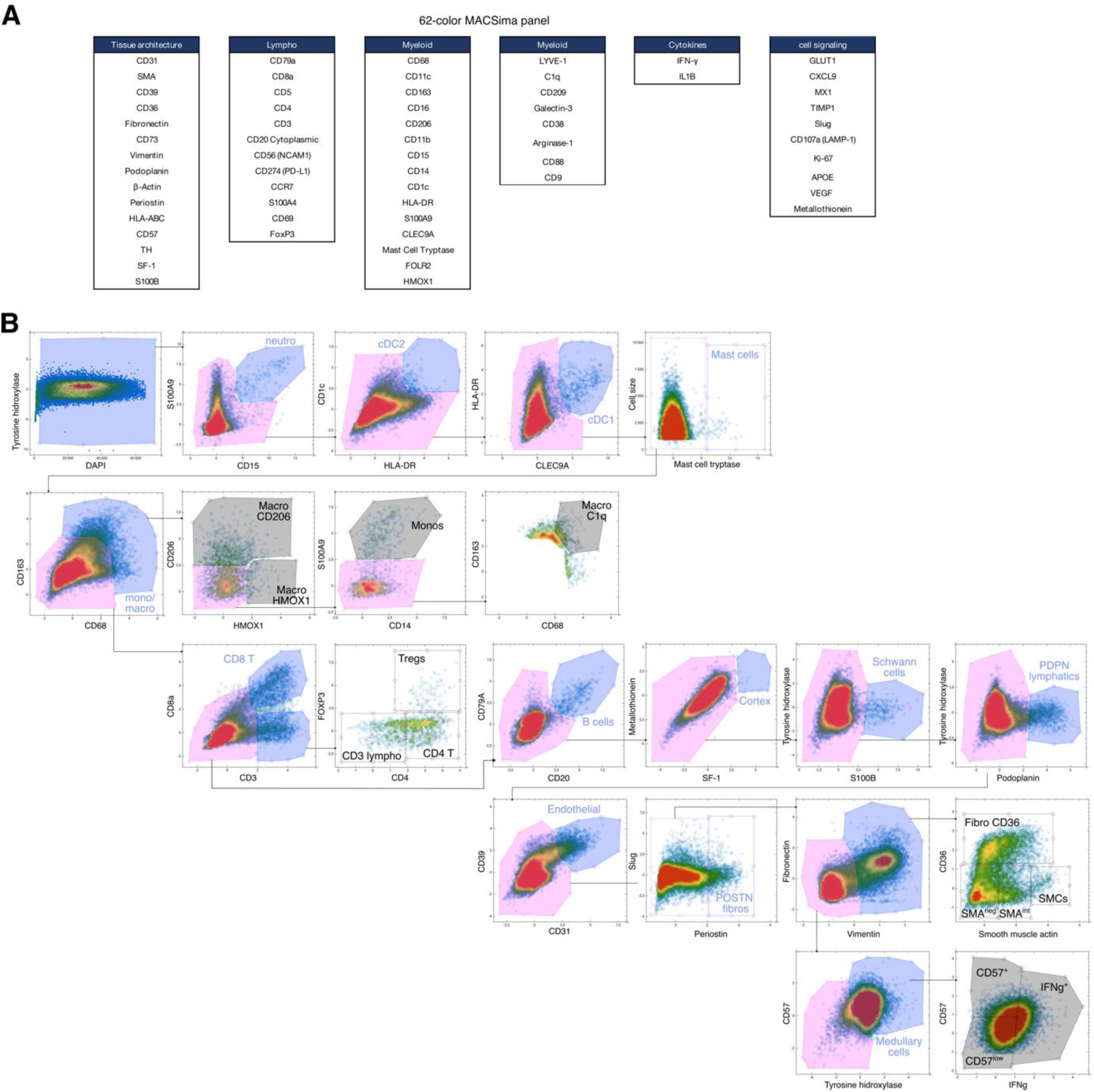
Gating strategy to annotate multiplex imaging MACSima data. **(A)** Panel used on multiplex immunofluorescence experiments. **(B)** Gating of cells on MACSiQview platform using segmentation performed with cellpose based on DAPI staining.

**Figure Supplementary 8.**
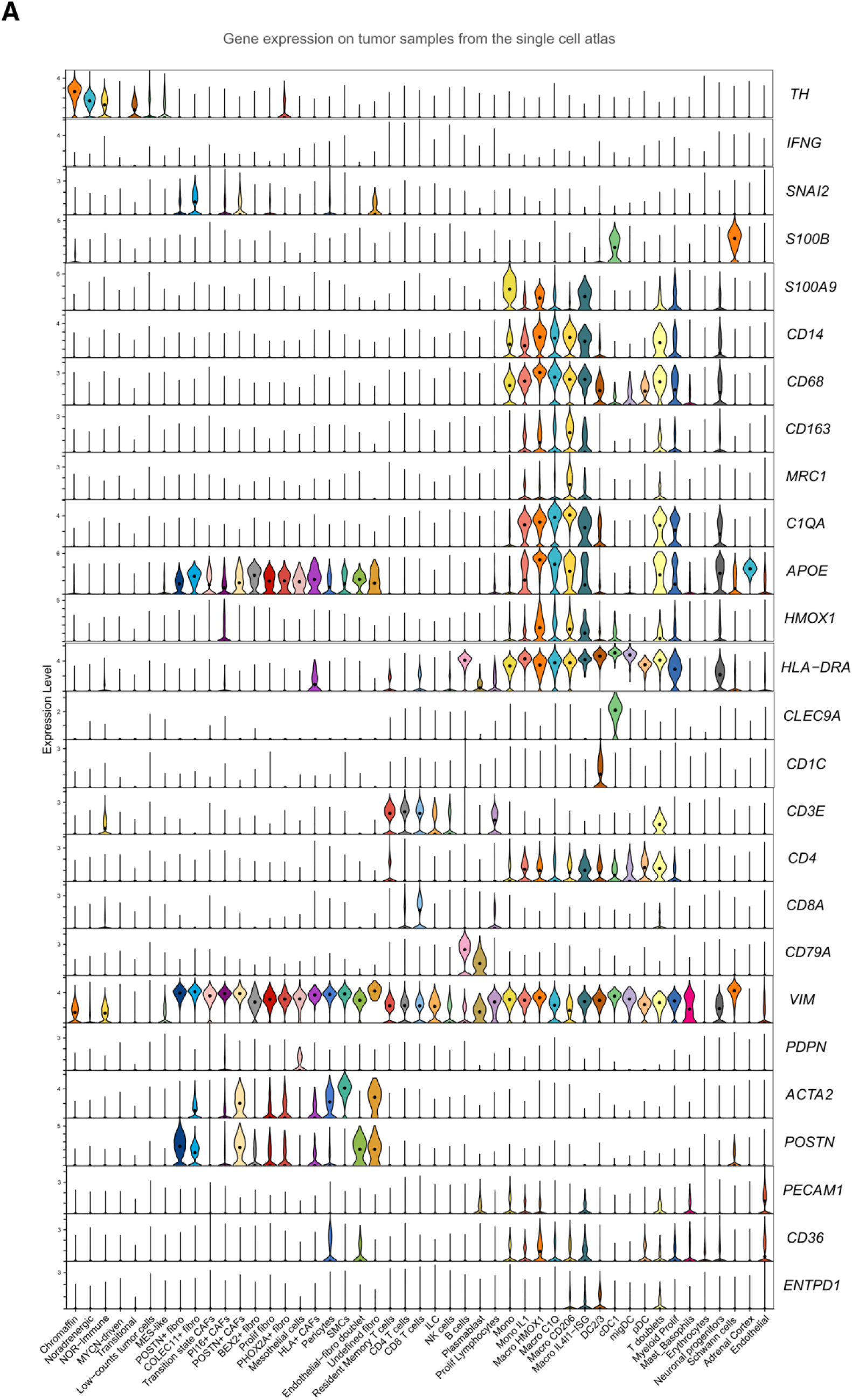
Expression of population-specific markers across all clusters of the single cell atlas. **(A)** Gene expression of markers used for multiplex imaging analysis on tumor samples from the single cell atlas. Points represent the median.

**Figure Supplementary 9.**
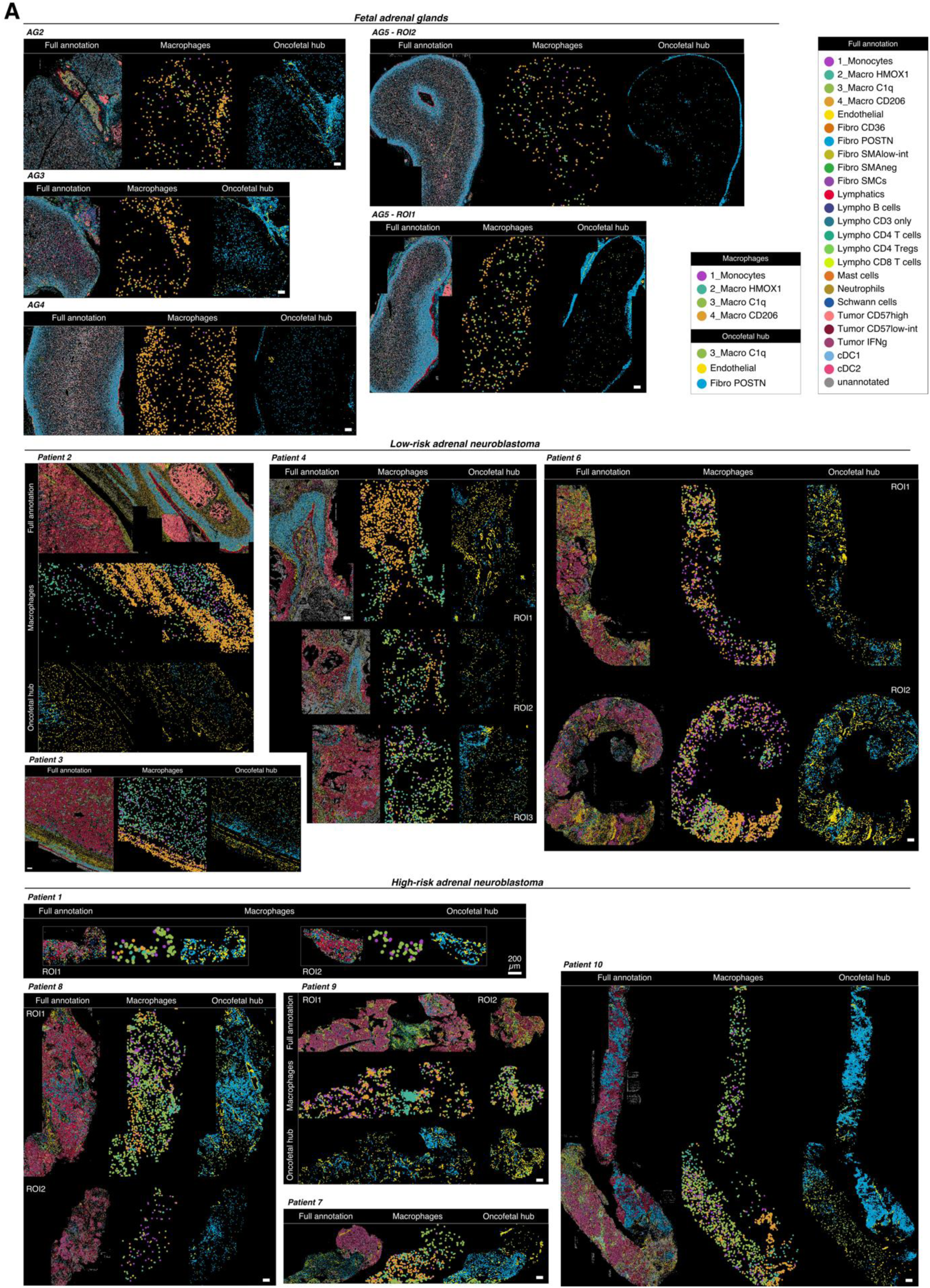
Cell annotation of all MACSima data. **(A)** Cell types in spatial coordinates for all the samples acquired and analyzed by the described MACSima pipeline. For each patient/sample/ROI, spatial plot bearing all the cell types (Full annotation), only Macrophages, or the Oncofetal hub formed by Macro C1Q, POSTN CAFs/fibros and endothelial cells.

**Figure Supplementary 10.**
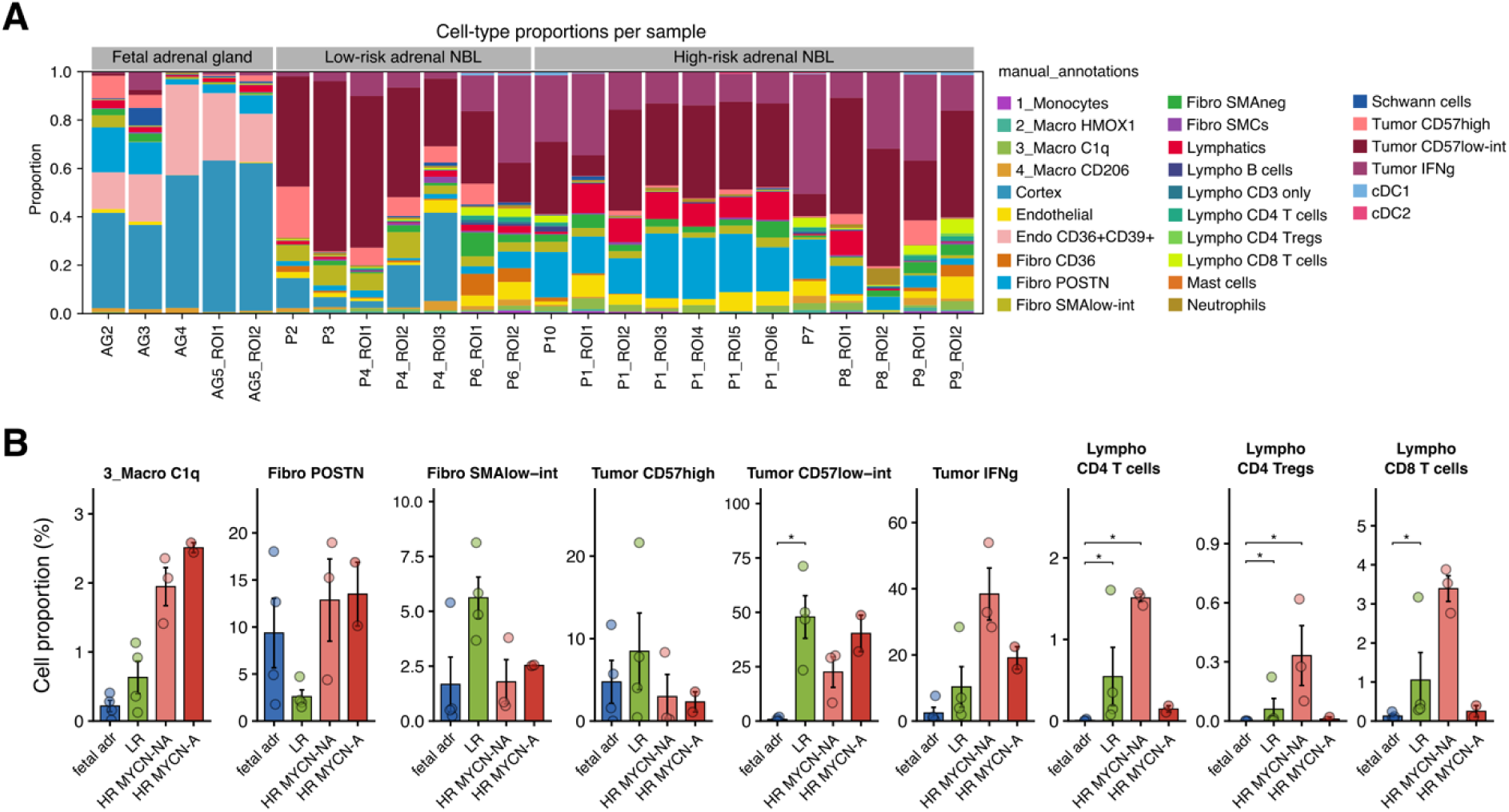
Analysis of cell composition in MACSima data. **(A)** Cell proportions of manually-gated cell populations per each ROI acquired on the MACSima-multiplex immunofluorescence experiments. **(B)** Proportions of manually-gated cell types aggregated per risk level, including MYCN amplification status. **(C)** Aggregated proportion of tumor, stromal and myeloid cells per risk. **(D-E)** Ratio of immune cells in tumoral **(D)** and stromal **(E)** niches.

**Figure Supplementary 11.**
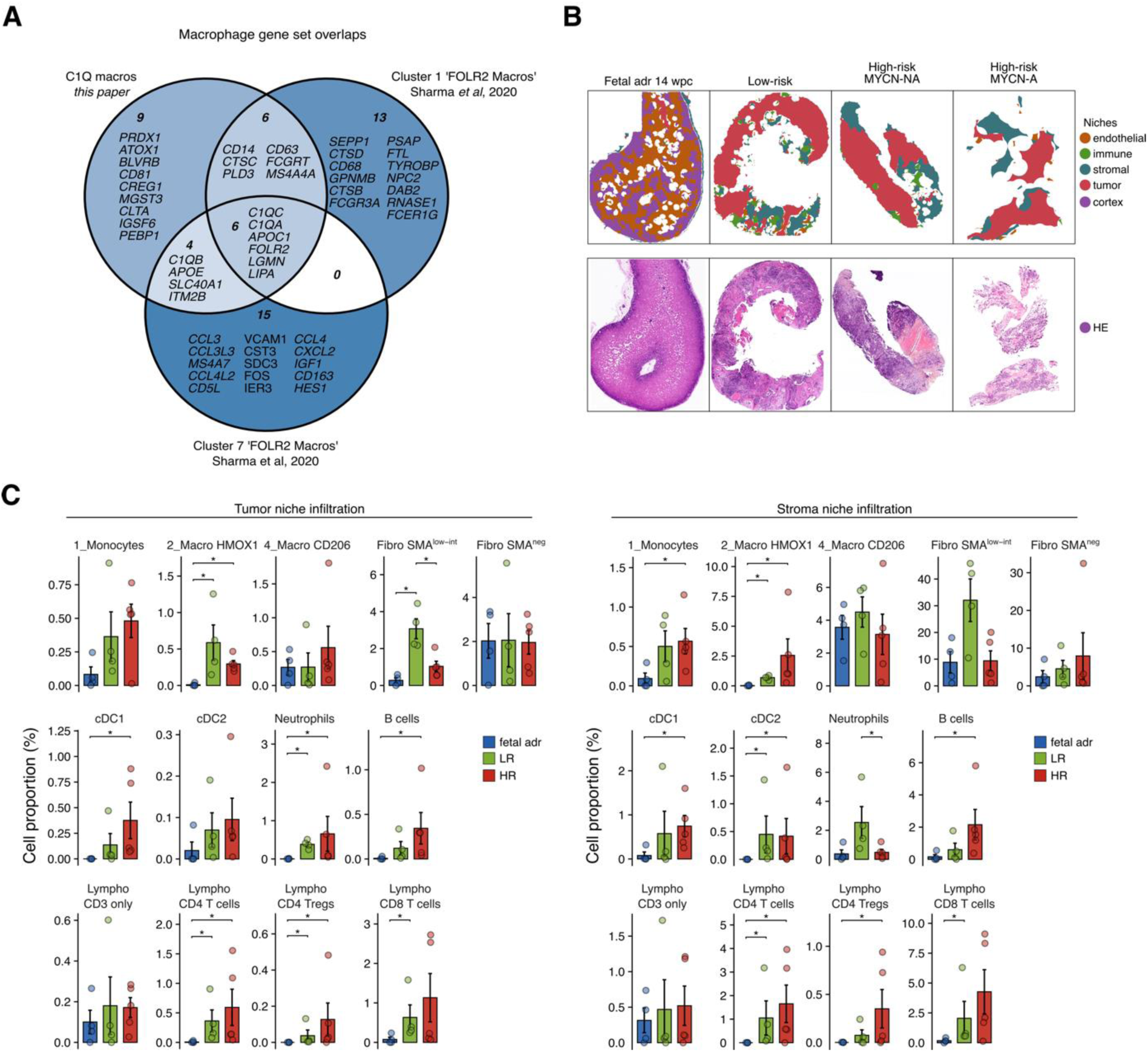
Spatial organization of POSTN⁺ fibroblast and macrophage niches in fetal and NBL adrenal gland. **(A)** Intersection of top 25 DEGs of C1Q macrophages and FOLR2 macrophages from Li *et a*l,^26^. composed of ‘Cluster 1’ and ‘Cluster 7’ in their paper. **(B)** Representative images of domains of the multiplex imaging data across risk and MYCN conditions. (**C)** Cell ratio per domain (tumor and stromal) among all cells by risk conditions. Bars represent the median. Dots represent individual patients. Pairwise group comparisons were performed using two-sided Welch’s t-tests (unequal variances assumed); *P < 0.05, **P < 0.01, ***P < 0.001.

**Figure Supplementary 12.**
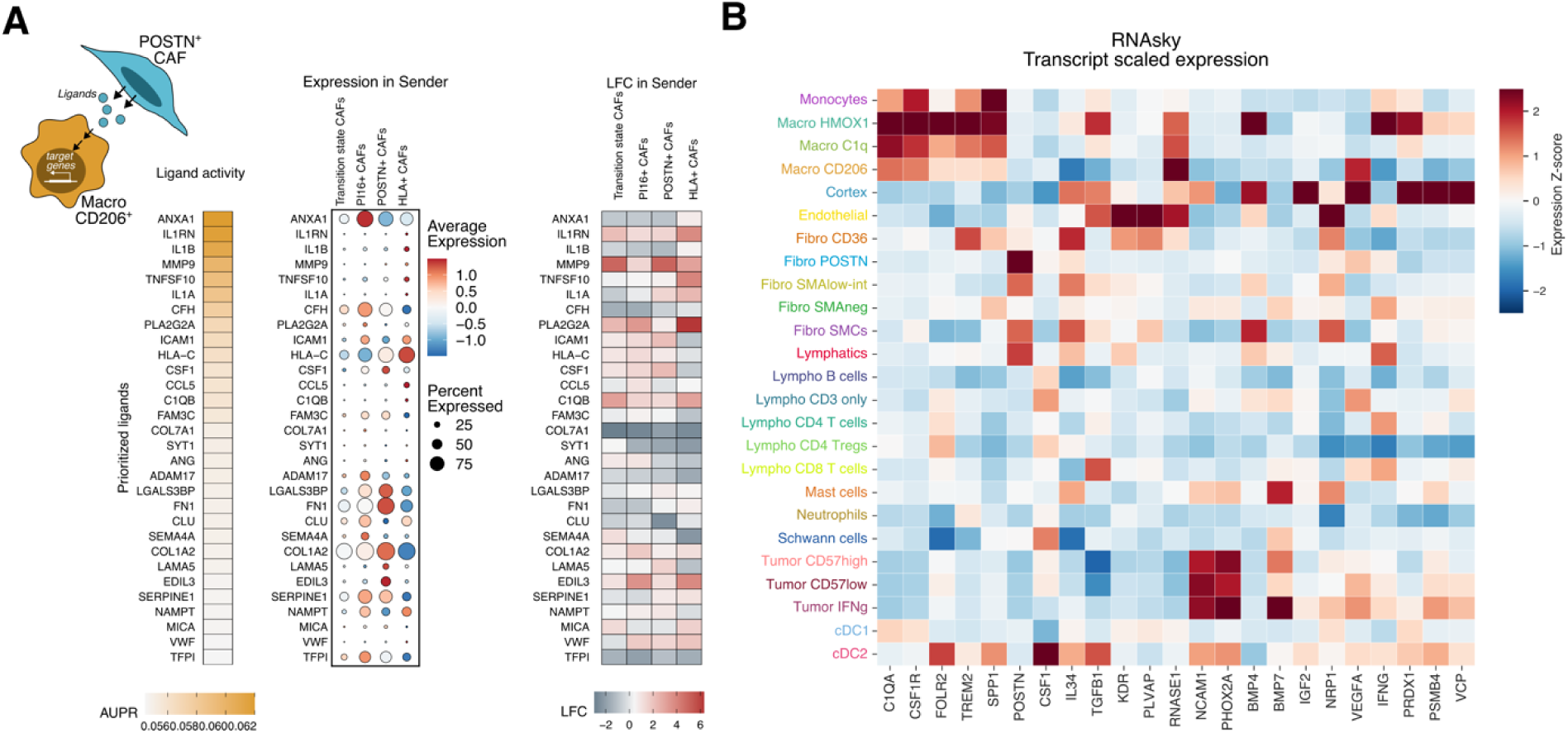
POSTN⁺ fibroblasts shape macrophage recruitment and differentiation. **(A)** NicheNet ligand activity analysis identifying fibroblast-derived ligands predicted to regulate gene expression in CD206⁺ macrophages. Left, top-ranked prioritized ligands from POSTN^+^ CAFs w hich receptors are expressed on CD206^+^ macrophages. Center, dot plot showing expression of top prioritized ligands across CAFs subsets. Right, differential expression (LFC, log fold change) of prioritized ligands between low and high-risk samples. **(B)** Expression of mRNA analyzed by RNAsky coupled to MACSima imaging. RNA counts w ere scaled per gene and then averaged for all the patients.

**Figure Supplementary 13.**
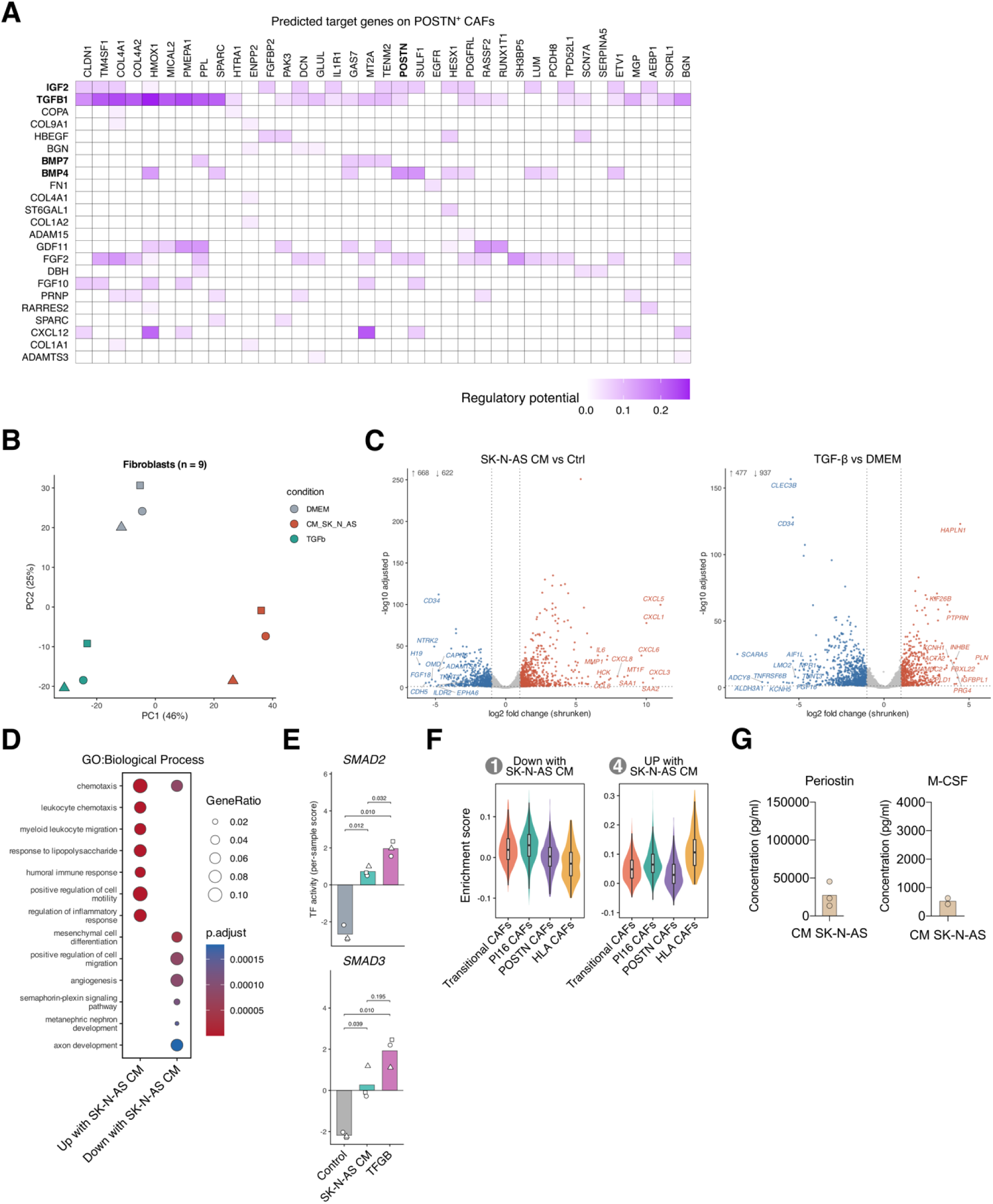
Tumor cells instruct POSTN⁺ fibroblasts into an oncofetal program. **(A)** NicheNet ligand activity analysis identifying tumor-derived ligands predicted to regulate gene expression in POSTN⁺ CAFs. Active ligand-receptor network showing the regulatory potential of inferred ligand-receptor interactions. **(B-F)** Bulk RNAseq analysis of fibroblast treated with SK-N-AS conditioned medium (CM) or TGF-β 2ng/ml. **(B)** Principal component analysis (PCA). **(C)** Volcano plots of differentially expressed genes betw een SK-N-AS CM- or TGF-β-treated fibroblast vs control fibroblast. **(D)** Top enriched GO: Biological Process pathways in Up- and Down-regulated genes after SK-N-AS CMtreatment. **(E)** Transcription factor (TF) activity of SMAD2 and SMAD3 across conditions. **(F)** Enrichment of genes exclusively regulated by SK-N-AS CM treatment on CAF clusters from the single-cell atlas. **(G)** ELISA measurement of Periostin and M-CSF secretion by tumor cells

**Figure Supplementary 14.**
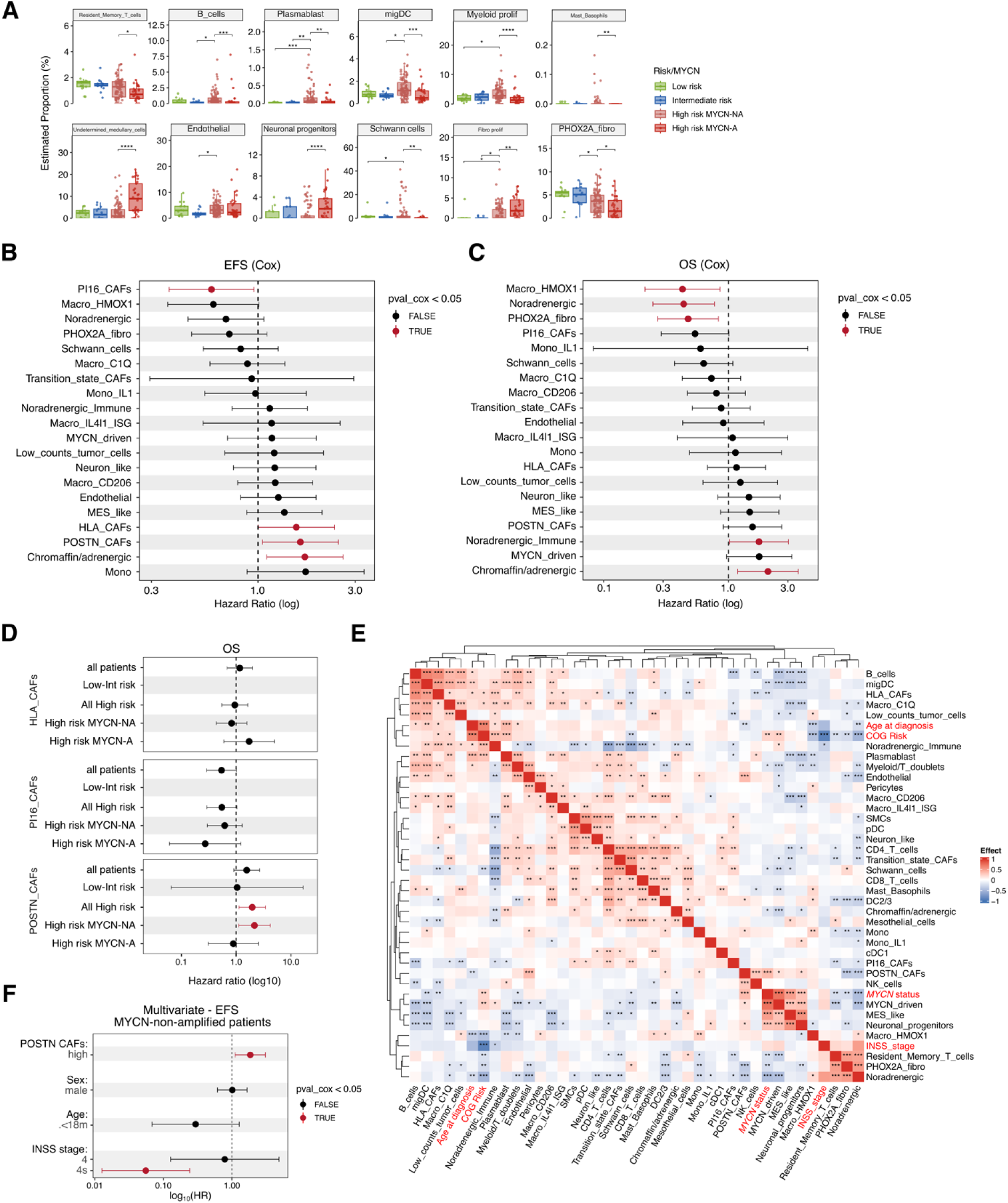
Analysis of independent bulk RNA-seq cohort validates POSTN as a clinically relevant population. **(A)** Estimated proportions of the atlas cell types. **(B-C)** Cox hazard ratio univariate model of the estimated proportions of tumor, fibroblast and myeloid populations. High/low defined with the median. Event-free survival (EFS, **B**) and overall survival (OS, **C**) are show n. **(D)** OS, cox hazard ratio univariate model of fibroblast populations and analyzed by patient’s risk groups. High/low defined w ith the median. **(E)** Correlation of all variables, including estimated cell proportions and clinical information. **(D)** Multivariate cox model including clinical data and POSTN fibroblasts estimated proportions taking only MYCN-non-amplified patients.

